# Glucose-Fatty Acid Metabolic Crosstalk Shapes Vascular Smooth Muscle Cell Identity and Abdominal Aortic Aneurysm

**DOI:** 10.64898/2026.12.09.772642

**Authors:** Yaozhong Liu, Yalun Cheng, Botao Zhu, Haocheng Lu, Ying Zhao, Xu Zhang, Zhenguo Wang, Ida Surakka, Lin Chang, Jifeng Zhang, Y. Eugene Chen, Yanhong Guo

## Abstract

Vascular smooth muscle cells (VSMCs) are essential for maintaining aortic integrity, yet the metabolic-epigenetic program that sustain their contractile identity remains poorly understood. Abdominal aortic aneurysm (AAA), a life-threatening vascular disorder characterized by the loss of VSMC contractile identity, is paradoxically inversely associated with hyperglycemia but positively associated with hyperlipidemia. Here we uncover a metabolic-epigenetic mechanism linking glucose-fatty acid crosstalk to VSMC identity and AAA pathogenesis. AAA is characterized by extensive remodeling of glucose and fatty acid metabolism, with VSMC contractile identity being better preserved in AAA patients with diabetes. In mouse models and cultured human aortic smooth muscle cells, glucose utilization supports, while excess fatty acid exposure disrupts the VSMC contractile identity. Mechanistically, the carnitine palmitoyltransferase 1 (CPT1A)-long chain acylcarnitine axis impairs glucose mitochondrial utilization, thereby reducing nuclear acetyl-CoA availability and histone acetylation at VSMC contractile gene loci. Exposure to palmitoylcarnitine promotes AAA development, whereas VSMC-specific deletion of *Cpt1a* preserves contractile identity and protects against AAA. Collectively, our findings establish CPT1A as a metabolic-epigenetic checkpoint linking glucose-fatty acid crosstalk to the maintenance of VSMC identity and aortic integrity. These findings provide a biological framework for understanding the opposing clinical associations of hyperglycemia and hyperlipidemia with AAA and identify metabolic-epigenetic regulation as a therapeutic opportunity for aneurysmal disease.

**Clinical Perspective:** *What Is New?:*

- This study integrates genetic, metabolomic, and transcriptomic analyses to identify glucose-fatty acid metabolic remodeling as a key determinant of VSMC dedifferentiation and AAA development.
- CPT1A-long-chain acylcarnitine (LCAC) axis impairs mitochondrial glucose utilization, thereby reducing nuclear acetyl-CoA availability and histone acetylation at VSMC contractile gene loci.
- Human AAA tissues have increased CPT1A expression and LCAC accumulations. Administration of palmitoylcarnitine promotes AAA development, whereas VSMC-specific *Cpt1a* deletion preserves VSMC contractile identity and protects against AAA in mice.

*What Are the Clinical Implications?:*

- These findings provide a metabolic-epigenetic explanation for the opposing clinical associations of hyperglycemia and hyperlipidemia with AAA.
- Targeting the CPT1A-long-chain acylcarnitine axis represents a potential therapeutic strategy for AAA.

## Introduction

Abdominal aortic aneurysm (AAA) is a life-threatening vascular disease with an estimated prevalence of 8% in men and 2% in women older than 65 years^1^. Despite advances in surgical and endovascular repair, no effective pharmacological therapy is available to prevent AAA progression or rupture^2^. Patients with small AAAs who do not meet the criteria for surgical intervention are generally managed through surveillance and remain at risk of aneurysm expansion and rupture^3^. Disruption of vascular smooth muscle cell (VSMC) homeostasis is a hallmark of aneurysmal degeneration^4^. In response to pathological stimuli, VSMCs lose their differentiated, contractile identity and acquire synthetic, proliferative, and inflammatory phenotypes^5, 6^. Maintenance of VSMC contractile identity requires coordinated transcriptional and epigenetic regulation and the chromatin landscape at smooth muscle contractile gene loci^5, 7^. However, the metabolic mechanisms that sustain this transcriptional and epigenetic program remain incompletely understood.

Metabolic remodeling of VSMC has emerged as an important contributor to cardiovascular diseases, including atherosclerosis, pulmonary hypertension, and aortic aneurysm^8–10^. Our recent study identified hypertriglyceridemia and increased fatty acid exposure as causal contributors to AAA development^11^. In contrast, diabetes has been well documented to be associated with a reduced risk of AAA^11, 12^, and decreased glucose metabolic activity has been observed in human AAA tissues^13^. These opposing observations raise the possibility that glucose and fatty acid metabolism may exert fundamentally distinct effects on VSMC identity and aortic homeostasis. Indeed, impaired mitochondrial glucose oxidation has been linked to VSMC dedifferentiation^9, 10, 12^, whereas excess fatty acid exposure disrupts VSMC homeostasis^11, 14^. However, whether reciprocal regulation of fatty acid and glucose utilization drives VSMC dedifferentiation and contributes to AAA pathogenesis remains unknown.

Metabolite-dependent epigenomic modification provides a potential mechanistic link between cellular metabolism and VSMC identity^15^. Glucose-derived carbon contributes to the production of acetyl-coenzyme A (acetyl-CoA), a critical metabolic substrate for histone acetylation^16, 17^. Following glycolysis, pyruvate enters mitochondria through mitochondrial pyruvate carrier (MPC) and supports citrate production through the tricarboxylic acid (TCA) cycle. Citrate can subsequently be exported to the cytosol and nucleus, where ATP-citrate lyase (ACLY) regenerates acetyl-CoA for histone acetylation^15, 16^. Thus, coupling glycolysis to mitochondrial pyruvate utilization may be essential for maintaining the nucleus-cytosolic acetyl-CoA pool and appropriate chromatin regulation. This mechanism may be particularly relevant to VSMCs, which rely substantially on glucose metabolism^9, 18^ and require histone acetylation to maintain their contractile transcriptional program^19^. Whether altered mitochondrial glucose utilization disrupts this metabolic-epigenetic coupling during AAA development, and whether this mechanism contributes to the inverse association between diabetes and AAA risk, remains unclear.

Glucose and fatty acid metabolism are reciprocally regulated^20^. Increased glucose oxidation can promote malonyl-CoA production, which inhibits carnitine palmitoyltransferase 1 (CPT1), a key enzyme controlling mitochondrial long-chain fatty acid oxidation. Located on the mitochondrial outer membrane, CPT1 catalyzes the conversion of long chain fatty acid (LCFA) into long-chain acylcarnitine (LCAC)^21^, which are transported across the inner mitochondrial membrane by carnitine-acylcarnitine translocase (CACT). Carnitine palmitoyltransferase 2 (CPT2) on the inner mitochondrial membrane then converts LCACs back into fatty acyl-CoAs for mitochondrial β-oxidation. Increased LCFAs and LCACs can suppress mitochondrial glucose oxidation through inhibition of the pyruvate dehydrogenase (PDH) complex^22, 23^. Moreover, an imbalance between LCACs production and mitochondrial utilization can lead to LCACs accumulation^21, 24^, which can directly impair mitochondrial membrane integrity, calcium homeostasis, and oxidative energetics^25–27^. Emerging evidence suggests that CPT1A-dependent fatty acid metabolism influences cellular function beyond its conventional role in energy production. For example, *Cpt1a* deficiency enhances glucose-driven mitochondrial oxidative phosphorylation in hematopoietic stem cells^28^, whereas CPT1A-dependent LCAC accumulation causes cardiomyocyte death following ischemia-reperfusion injury^29^. Moreover, excessive LCACs are associated with a poor prognosis in patients with acute myocardial infarction (AMI)^29^. We and others have recently linked dysregulated LCFA metabolism to aortic aneurysm and dissection^11, 30^. Whether CPT1-LCAC axis may represent a metabolic node linking fatty acid availability to mitochondrial glucose utilization and VSMC phenotypic regulation during AAA development remains unknown.

Here we identify glucose-fatty acid metabolic crosstalk as a critical determinant of VSMC identity and AAA pathogenesis. We demonstrate remodeling of glucose and fatty acid metabolism in human AAA tissues and relative preservation of VSMC contractile identity in AAA patients with diabetes. Using complementary in vivo and in vitro models of increased glucose and fatty acid availability, we show that increased glucose availability and utilization support the differentiated VSMC phenotype, whereas excess fatty acid exposure suppresses mitochondrial glucose oxidation and promotes VSMC dedifferentiation. Mechanistically, we identify CPT1A, the predominant CPT1 isoform in VSMC, as a master regulator of fatty acid-glucose metabolic balance and VSMC phenotypic identity. CPT1A downregulation enhances glycolysis and mitochondrial pyruvate utilization, whereas CPT1A upregulation impairs mitochondrial utilization of glucose-derived pyruvate while inducing compensatory aerobic glycolysis and lactate accumulation. This metabolic uncoupling diminishes nuclear acetyl-CoA availability and histone acetylation at VSMC contractile gene loci, thereby compromising the contractile transcriptional program. *In vivo*, palmitoylcarnitine [CAR(16:0)] exposure exacerbates AAA development in angiotensin II (AngII)-infused mice, whereas VSMC-specific *Cpt1a* deletion preserves mitochondrial oxidative metabolism, maintains VSMC contractile identity, and protects against AAA development. Together, our findings establish CPT1A as a metabolic-epigenetic checkpoint through fatty acid-glucose metabolic reprogramming, providing a mechanistic framework for understanding the opposing clinical association of diabetes and hyperlipidemia with AAA and revealing the CPT1A-LCAC axis as a potential therapeutic target.

## Methods

The data, analytic methods, and codes will be made available to other researchers for reproducing from the corresponding author upon reasonable request. A detailed description of the methods is available in the Supplemental Materials. All animal procedures followed the protocols approved by the Institutional Animal Care & Use Committee (IACUC) at the University of Michigan (PRO00011743 and PRO00012450).

### Statistical analysis

Analyses of RNA sequencing and genetic data were performed using R language (v4.3.0). Statistical analyses of other data were conducted using GraphPad Prism 11. Most of the data are presented as mean ± standard error of the mean (SEM). The distribution of data was assessed using the Kolmogorov-Smirnov test (for n > 4) or the Shapiro-Wilk test (for n ≤ 4). For normally distributed data, unpaired t-tests with (unequal variances) or without (equal variances) Welch correction were used to compare two groups. One-way analysis of variance (ANOVA) was used to compare multiple groups. Two-way ANOVA followed by the Sidak correction was used to analyze experiments with two independent factors, and the Sidak method was applied for multiple comparison correction. For non-normally distributed data, Mann-Whitney U tests were used to compare two groups. Given the high potential for unequal variances in real-time PCR and metabolomics data, unpaired t-test with Welch’s correction was used by default to compare two groups with normally distributed data. A *P*-value less than 0.05 was considered statistically significant.

## Results

### Glucose and fatty acid exert opposing effects on VSMC contractile identity

Consistent with epidemiological observations linking diabetes to a reduced risk of AAA, our previous Mendelian randomization (MR) analysis identified opposing associations of circulating fatty acids and glucose with AAA risk^11^. To strengthen these findings, we performed two-sample MR using a recently published metabolomics genome-wide association study (GWAS) meta-analysis involving > 600,000 individuals^31^. A genetically predicted 1-standard deviation (SD) increase in circulating total fatty acid was associated with a 37% higher risk of AAA, whereas a corresponding increase in glucose was associated with a 21% lower risk (**Figure.1a**). Metabolomic profiling (**Figure.1b**) further identified increased long chain fatty acids (LCFAs) in human AAA tissues (**Figure.1c**), whereas glycolytic and pentose phosphate pathway (PPP) intermediates and acetyl-CoA levels were decreased, suggesting a profound alteration in glucose and fatty acid metabolism in the aneurysmal aortic wall (**Figure.1d**). Given the central role of VSMC phenotypic modulation in AAA pathogenesis, these findings prompted us to investigate whether the alterations in the balance between glucose and fatty acid metabolism contribute to VSMC phenotypic changes during AAA development.

**Figure. 1:**
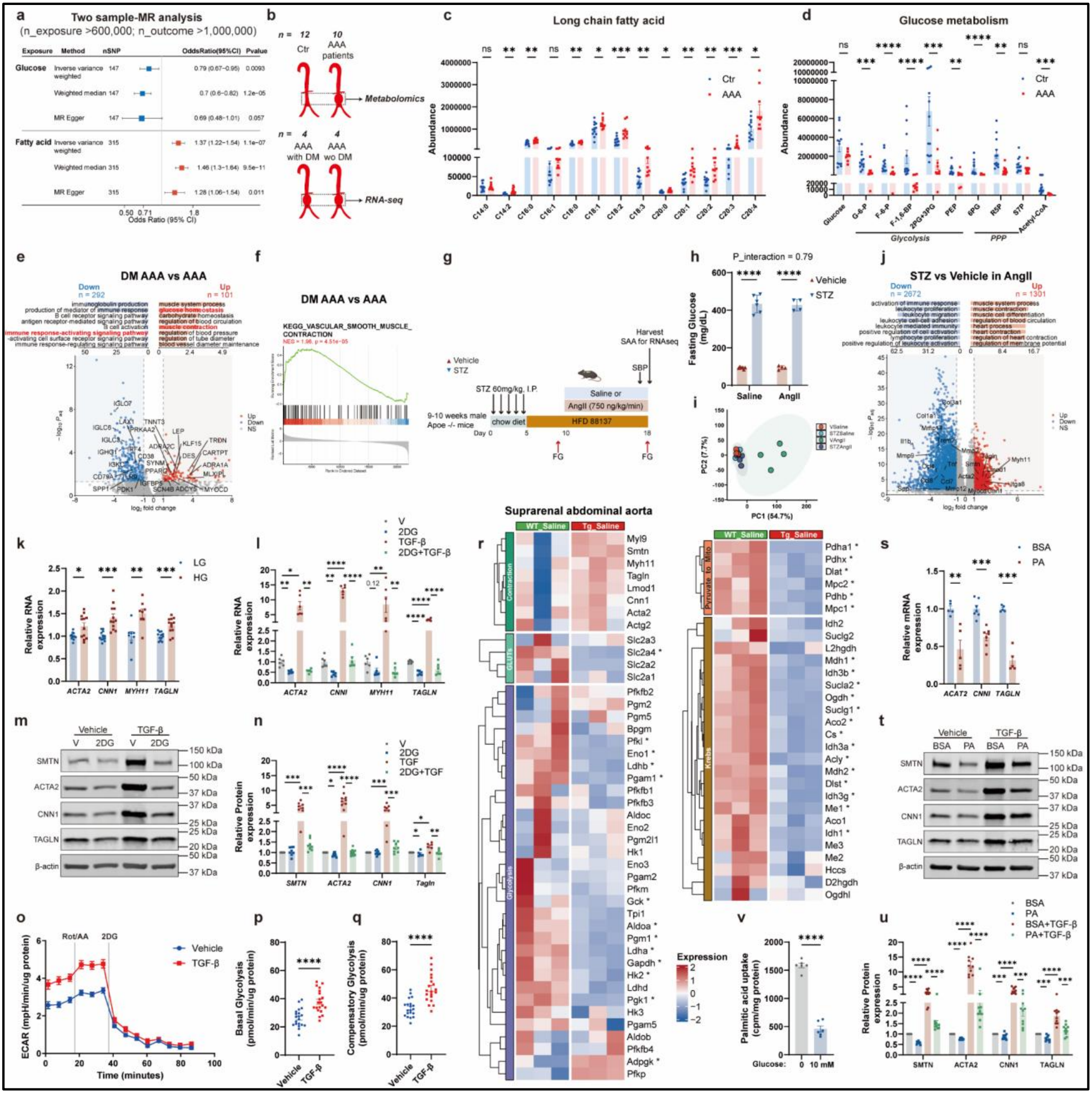
Glucose and fatty acid exert opposing effects on VSMC contractile identity. **a**, Two-sample mendelian randomization to detect the causal effects of circulating glucose and total fatty acid levels on abdominal aortic aneurysm (AAA) risk. **b**, Schematic design: up, human AAA tissues and non-aneurysmal abdominal aortic tissues from donors were sent for metabolomics; bottom, AAA tissues from age- and sex-matched patients with and without type 2 diabetes were sent for RNA sequencing (RNA-seq). **c-d**, Levels of long chain fatty acids (**c**) and glucose metabolism related metabolites (**d**) in human AAA tissues compared with control aortic tissues. **e**, Volcano plot (bottom) and Gene Ontology biological process enrichment analysis (up) of differentially expressed genes (|Log2 fold change| > 1, P_adj < 0.05, AAA with type 2 diabetes vs AAA without diabetes). **f**, Gene set enrichment analysis of “KEGG vascular smooth muscle cell contraction” pathway. All genes were ranked according to the Wald statistic obtained from DESeq2. **g**, Experimental design of the STZ-induced diabetic AAA RNA-seq study. 9-10 weeks old male *Apoe*^-/-^ mice were administered streptozotocin (STZ, 60 mg/kg/day, I.P.) for five consecutive days followed by a high-fat diet to induce hyperglycemia. On day 10, mice were infused with saline or AngII (750 ng/kg/min) subcutaneously for another 8 days. Mice were then euthanized and suprarenal abdominal aortas (SAAs) were collected for RNA-seq. **h**, Fasting blood glucose levels measured before tissue harvest. **i**, Principal component analysis (PCA) plot of transcriptomic data. **j**, Volcano plot (bottom) and Gene Ontology biological process enrichment of differentially expressed genes in SAAs (|Log2 fold change| > 1, P_adj <0.05, STZ + AngII vs vehicle + AngII). **k**, Human aortic smooth muscle cells (HASMCs) were starved in low glucose medium (LG, 1.7 mM) for 24 hours. The cells were then refreshed with LG or high glucose (HG, 25 mM glucose) medium for another 24 hours. Total RNA was extracted for qRT-PCR to detect the expression of VSMC contractile markers (n = 8-12/group, data from 3-5 independent experiments). **l-n**, HASMCs were starved in OptiMEM for 24 hours, followed by incubation with TGF-β (10 ng/ml) or vehicle in the presence or absence of 2-deoxy-D-glucose (2DG, 10 mM) for another 24 hours. Total RNA (**l**, n = 6/group, data from 2 independent experiments) or total protein (**m, n,** quantification data from 5-10 independent experiments) was harvested to assess VSMC contractile markers expression. **o-q**, HASMCs were starved in OptiMEM for 24 hours, followed by incubation with TGF-β (10 ng/ml) or vehicle for another 24 hours. Seahorse glycolytic rate assay was then performed. **o**, tracing of the extracellular acidification rate (ECAR); **p**, basal glycolysis rate; **q**, compensatory glycolysis rate. **r**, 14-18-week-old h*APOC3* Tg mice and littermate wild type (WT) mice were infused with saline for 14 days. SAAs were then collected for RNA-seq. Shown are the expression levels of genes involved in VSMC contraction, glucose transport, glycolysis, mitochondrial pyruvate import, and the Krebs cycle. * Indicate differentially expressed genes (|Log2 fold change| > log2(1.5), P_adj < 0.05). **s**, HASMCs were starved in OptiMEM for 24 hours, followed by incubation with palmitic acid (PA, 250 µM) or vehicle (BSA) for another 24 hours. Total RNA was extracted for qRT-PCR (n = 5-7/group, data from 2-3 independent experiments). **t-u**, HASMCs were starved in OptiMEM for 24 hours, followed by incubation with PA (250 µM) or vehicle along with TGF-β (10 ng/ml) or vehicle for another 24 hours. Total protein was harvested for Western blot analysis (quantification data from 10 independent experiments). **v**, Palmitic acid uptake in the absence or presence of glucose (10 mM). HASMCs Data are presented as dots and Mean ± SEM (**c-d**, **h**, **k-l, n, p-q, s, u-v**). Statistical analyses were conducted as follows: Unpaired t-test or Mann-Whitney U test for **c-d**; Two-way ANOVA followed by Sidak post hoc analysis for **h**; Unpaired t-test for **k**, **p-q**, **s**, **v**; Unpaired t-test with Bonferroni correction for **l**; Mann-Whitney U test for **n**, **u**. *, P < 0.05; **, P < 0.01; ***, P < 0.001; ****, P < 0.0001; ns, non-significant; MR, mendelian randomization; G-6-P, glucose 6-phosphate; F-6-P, fructose 6-phosphate; F-1,6-BP, fructose 1,6-bisphosphate; 2-PG, 2-Phosphoglycerate; 3-PG, 3-phosphoglycerate; PEP, phosphoenolpyruvate; 6PG, 6-phosphogluconate; R5P, ribose 5-phosphate; S7P, sedoheptulose 7-phosphate; PPP, pentose phosphate pathway; DM, diabetes mellitus; STZ, streptozotocin; SBP, systolic blood pressure. LG, low glucose; HG, high glucose; 2DG, 2-deoxy-D-glucose; Rot/AA, rotenone and antimycin A; WT, wild type; Tg, transgenic; PA, palmitic acid.

To gain mechanistic insights into the protective association of hyperglycemia with AAA, we performed bulk RNA sequencing (RNA-seq) on AAA tissues from patients with or without type 2 diabetes (**Figure.1b**). These analyses revealed reduced expression of inflammatory genes and increased expression of genes involved in glucose homeostasis and VSMC contraction in patients with diabetes compared with those without diabetes (**Figure.1e, f, Supplementary Table 1, 2**). To determine whether experimental hyperglycemia recapitulates these changes, we induced diabetic condition with streptozotocin (STZ) in high fat diet fed apolipoprotein E (*Apoe*) -deficient mice, followed by saline or AngII infusion for 8 days and performed RNA-seq on suprarenal abdominal aortas (SAAs) (**Figure.1g**). STZ treatment significantly elevated blood glucose levels without affecting blood pressure. STZ-induced diabetic condition largely attenuated both AngII-induced upregulation of inflammatory gene expression and downregulation of VSMC contractile genes (**Figure.1h-j**, **Supplementary Fig.1a-e**, **Supplementary Table 3**). Moreover, we reanalyzed our previously published RNA-seq data from low-density lipoprotein receptor (*Ldlr)* -deficient mice with varying AAA severity^32^. This analysis revealed a progressive downregulation of genes involved in mitochondrial glucose utilization, accompanied by a loss of VSMC contractile markers with increasing AAA severity (**Supplementary Fig.1f**). In contrast to the protective phenotype of diabetes, in hypertriglyceridemia human *APOC3* transgenic (Tg) mice, elevated lipid availability amplified AngII-induced transcriptional changes, as evidenced by enhanced activation of inflammatory and extracellular matrix (ECM) remodeling programs and greater suppression of VSMC contractile genes (**Supplementary Fig.1g-i, Supplementary Table 4**).

To directly investigate the metabolic regulation of VSMC phenotype, we first examined the effects of glucose availability and glycolytic inhibition in cultured human aortic smooth muscle cells (HASMCs). High glucose increased VSMC contractile marker expression (**Figure.1k**), whereas the glycolytic inhibitor, 2-Deoxy-D-glucose (2-DG), reduced basal and nearly abolished transforming growth factor-beta (TGF-β)-induced contractile gene expression **(Figure.1l-n)**. TGF-β, a key regulator of VSMC differentiation and the maintenance of the contractile phenotype^33, 34^, enhanced glycolytic activity, activated glucose metabolic programs, and suppressed fatty acid metabolic programs (**Figure.1o-q and Supplementary Fig.1j**). TGF-β also increased the expression of genes involved in glycolysis and pyruvate mitochondrial utilization, such as phosphofructokinase, platelet (*PFKP*), pyruvate dehydrogenase E1 subunit alpha 1 (*PDHA1*), pyruvate dehydrogenase E1 subunit beta (*PDHB*), and dihydrolipoamide S-acetyltransferase (*DLAT*), which were attenuated by 2-DG (**Supplementary Fig.1l**, **Supplementary Table 5**).

Of note, we observed that suprarenal abdominal aortas from hAPOC3-Tg mice exhibited suppression of glucose metabolic genes, particularly those involved in pyruvate metabolism (**Figure.1r**). Consistently, palmitic acid (PA, 250 µM) reduced VSMC contractile marker expression and suppressed TGF-β-induced glucose metabolic program (**Fig.1s-u and Supplementary Fig.1k**). PA broadly suppressed genes involved in mitochondrial pyruvate transport, oxidation, and key enzymes in the TCA cycle (**Supplementary Fig.1m**, **Supplementary Table 6**). Conversely, glucose inhibited PA uptake (**Fig.1v**), further suggesting reciprocal regulation of glucose and fatty acid metabolism in VSMCs.

Collectively, evidence from human AAA tissues, cultured HASMCs, and experimental mouse AAA models suggests that enhanced glucose utilization supports the contractile VSMC state, whereas excess fatty acid suppresses mitochondrial glucose utilization and promotes VSMC phenotypic modulation. These findings implicate impaired mitochondrial glucose utilization as a potential mechanism linking metabolic imbalance to VSMC phenotypic modulation during AAA development.

### CPT1A governs metabolic balance and VSMC phenotype

The opposing effects of glucose and fatty acid on VSMC contractile identity prompted us to investigate the molecular regulators of this metabolic balance. To capture early transcriptional changes, we performed RNA-seq in HASMCs following 6 h of PA or TGF-β treatment. Reasoning that genes reciprocally regulated by these treatments may represent upstream regulators of VSMC phenotype, we identified 53 candidate genes, among which CPT1A showed the strongest induction by PA and was suppressed by TGF-β (**Figure.2a**, **Supplementary Table 7**).

**Figure. 2:**
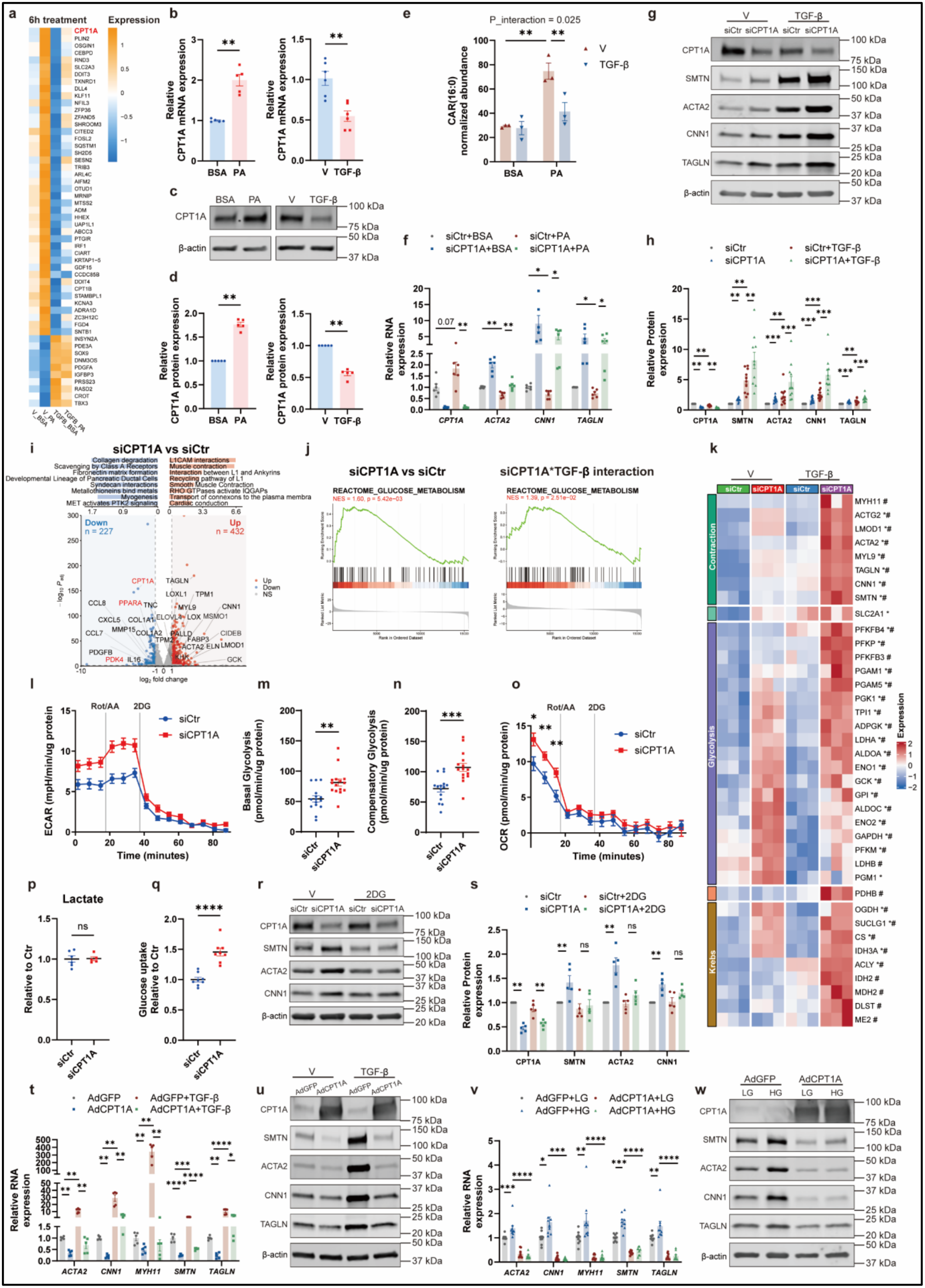
CPT1A governs metabolic balance and VSMC phenotype. **a**, HASMCs were starved in OptiMEM for 24 hours, followed by incubation with palmitic acid (PA, 250 µM) or vehicle along with TGF-β (10 ng/ml) or vehicle for another 6 hours. Total RNA was extracted for RNA-seq. Shown are the expression levels of genes oppositely regulated by PA and TGF-β (|Log2 fold change| > log2(1.3), P_adj < 0.05). **b-d,** HASMCs were starved in OptiMEM for 24 hours, followed by incubation with PA (250 µM) or vehicle (left); or TGF-β (10 ng/ml) or vehicle (right) for another 24 hours. Total RNA (**b**, n = 5-6/group, data from 2 independent experiments) or total protein (**c-d,** quantification data from 5 independent experiments) was harvested to detect the CPT1A gene expression. **e**, HASMCs were starved in OptiMEM for 24 hours and then incubated with PA (250 µM) or vehicle along with TGF-β (10 ng/ml) or vehicle for another 4 hours. Whole cells were harvested for metabolomics to detect the palmitoylcarnitine [CAR(16:0)] levels. **f**, HASMCs were transfected with siCPT1A or siCtr at 16 nM with RNAiMAX for 48 hours in OptiMEM, and then treated with PA (250 µM) or vehicle for another 24 hours. Total RNA was extracted for qRT-PCR (n = 6/group, data from 2 independent experiments). **g-h**, HASMCs were transfected with siCPT1A or siCtr at 16 nM for 48 hours, and then treated with TGF-β (10 ng/ml) or vehicle for another 24 hours. Total protein was extracted for Western blot (quantification data from 10 independent experiments). **i**, HASMCs were transfected with siCPT1A or siCtr at 16 nM for 48 hours, and then treated with TGF-β (10 ng/ml) or vehicle for another 24 hours. Total cell RNA was extracted for RNA-seq. Shown are the volcano plot (bottom) and Gene Ontology biological process enrichment (up) of differentially expressed genes (|Log2 fold change| > 1, Padj <0.05, siCPT1A vs siCtr under vehicle-treated conditions). **j**, Gene set enrichment analysis of “Reactome glucose metabolism” pathway. Genes were ranked according to the Wald statistic obtained from DESeq2 for the comparison between siCPT1A and siCtr under vehicle-treated conditions (left) or for the interaction term between CPT1A knockdown and TGF-β treatment (right). **k**, Heatmap showing the upregulated genes in CPT1A knockdown condition involved in VSMC contraction, glucose transport, glycolysis, mitochondrial pyruvate import, and the Krebs cycle. * or ^#^ indicates Padj < 0.05 in either vehicle or TGF-β treated condition. **l-o**, HASMCs were transfected with siCPT1A or siCtr at 16 nM for 48 hours in OptiMEM. Seahorse glycolytic rate assay was then performed. **l**, tracing of the extracellular acidification rate (ECAR); **m**, basal glycolysis rate; **n**, compensatory glycolysis rate; **o**, tracing of the oxygen consumption rate (OCR). **p-q**, HASMCs were transfected with siCPT1A or siCtr at 16 nM 48 hours. Whole cell lactate level (**p**) and glucose uptake (**q**) were measured. **r-s**, HASMCs were transfected with siCPT1A or siCtr at 16 nM for 6 hours, which were then refreshed with OptiMEM in the presence or absence of 2-deoxy-D-glucose (2DG, 10 mM) for another 42 hours. Total protein was extracted for Western blot (quantification data from 5 independent experiments). **t-u**, HASMCs were transfected with adenovirus GFP (AdGFP) or CPT1A (AdCPT1A) at 20 MOI for 18-22 hours in a growth medium, which were then refreshed with OptiMEM for another 24 hours. The cells were then treated with TGF-β (10 ng/ml) or vehicle for another 24 hours. Total RNA was extracted for qRT-PCR (**t,** n = 5/group, data from 2 independent experiments); or, total protein was extracted for Western blot (**u,** representative image). **v-w**, HASMCs were transfected with AdGFP or AdCPT1A (20 MOI) for 18-22 hours in a growth medium, then refreshed with low glucose medium (LG, 1.7mM glucose) for another 24 hours. The cells were then refreshed with LG or high glucose (HG, 25 mM glucose) medium for another 24 hours. Total RNA was extracted for qRT-PCR (**v**, n = 9/group, data from 4 independent experiments); or, total protein was extracted for Western blot (**w**, representative image). Data are presented as dots and Mean ± SEM (**b**, **d**, **e**, **f**, **h**, **m-n**, **p-q**, **s-t**, **v**). Statistical analyses were conducted as follows: Unpaired t-test for **b**, **n-q**; Mann-Whitney U test for **d**, **h**, **m**, **s**; Two-way ANOVA followed by Sidak post hoc analysis for **e**; Unpaired t-test or Mann-Whitney U test followed by Bonferroni correction for **f**, **t**, **v**. *, P < 0.05; **, P < 0.01; ***, P < 0.001; ****, P < 0.0001; ns, non-significant; PA, palmitic acid; CAR(16:0), palmitoyl-carnitine; Rot/AA, rotenone and antimycin A; 2DG, 2-deoxy-D-glucose; LG, low glucose; HG, high glucose.

CPT1 controls mitochondrial LCFA entry and is the rate-limiting enzyme of LCFA oxidation^21^. CPT1A was the predominant CPT1 isoform expressed in human aortic tissue and cultured HASMCs, whereas CPT1B expression was minimal **(Supplementary Fig.2a-d)**. We confirmed the reciprocal regulation of CPT1A expression by PA and TGFβ (**Figure.2b-d**). The inhibitory effect of TGF-β on CPT1A was further supported by reduced levels of palmitoyl-carnitine [CAR(16:0)], a direct product of CPT1A activity, in PA-treated HASMCs (**Figure.2e**). These results identified CPT1A as a candidate metabolic regulator linking excessive fatty-acid exposure to VSMC contractile phenotype. In support of this, CPT1A knockdown attenuated PA-induced downregulation of VSMC contractile markers and enhanced both basal and TGF-β-induced contractile gene expression **(Figure.2f-h)**. Pharmacological inhibition of CPT1 using etomoxir also increased VSMC contractile marker expression (**Supplementary Fig.2e**). Transcriptomic analysis further revealed upregulated VSMC contractile and differentiation programs and suppression of collagen degradation pathways following CPT1A knockdown (**Figure.2i**).

CPT1A knockdown (**Figure.2i**, **Supplementary Table 8**) decreased the expression of peroxisome proliferator-activated receptor alpha (*PPARA*), the master transcription factor that regulates fatty acid metabolism, and pyruvate dehydrogenase kinase 4 (PDK4), suggesting a metabolic shift away from fatty acid oxidation and toward mitochondrial pyruvate utilization. Gene Set Enrichment Analysis (GSEA) revealed CPT1A knockdown enhanced glucose metabolic programs indicated by lots of upregulated glycolytic genes and potentiated their induction by TGF-β **(Figure.2j-k)**. Consistently, CPT1A knockdown increased glycolytic rate, oxygen consumption, and glucose uptake without concomitant lactate accumulation (**Figure.2l-q**), suggesting enhanced glucose utilization and potentially increased mitochondrial glucose utilization. Importantly, glycolytic inhibition with 2-DG largely abolished the induction of VSMC contractile markers by CPT1A knockdown (**Figure.2r, s**), indicating that glucose metabolism is required for its pro-differentiation effects.

Conversely, CPT1A overexpression markedly suppressed VSMC contractile marker expression and abolished the pro-differentiation effects of both TGF-β and high glucose (**Figure.2t-w**). Taken together, these findings identify CPT1A as a key regulator of the metabolic balance and VSMC phenotype. Suppression of CPT1A enhances glucose utilization and favors the contractile state, whereas elevated CPT1A expression promotes the loss of contractile identity.

### CPT1A-mediated LCAC accumulation impairs mitochondrial glucose utilization

Interestingly, CPT1A overexpression did not affect glucose uptake (**Figure.3a**), suggesting that its suppression of glucose-supported VSMC differentiation was attributable to altered intracellular glucose metabolism rather than reduced glucose availability. We therefore investigated whether CPT1A regulates the mitochondrial utilization of glucose-derived pyruvate.

**Figure. 3:**
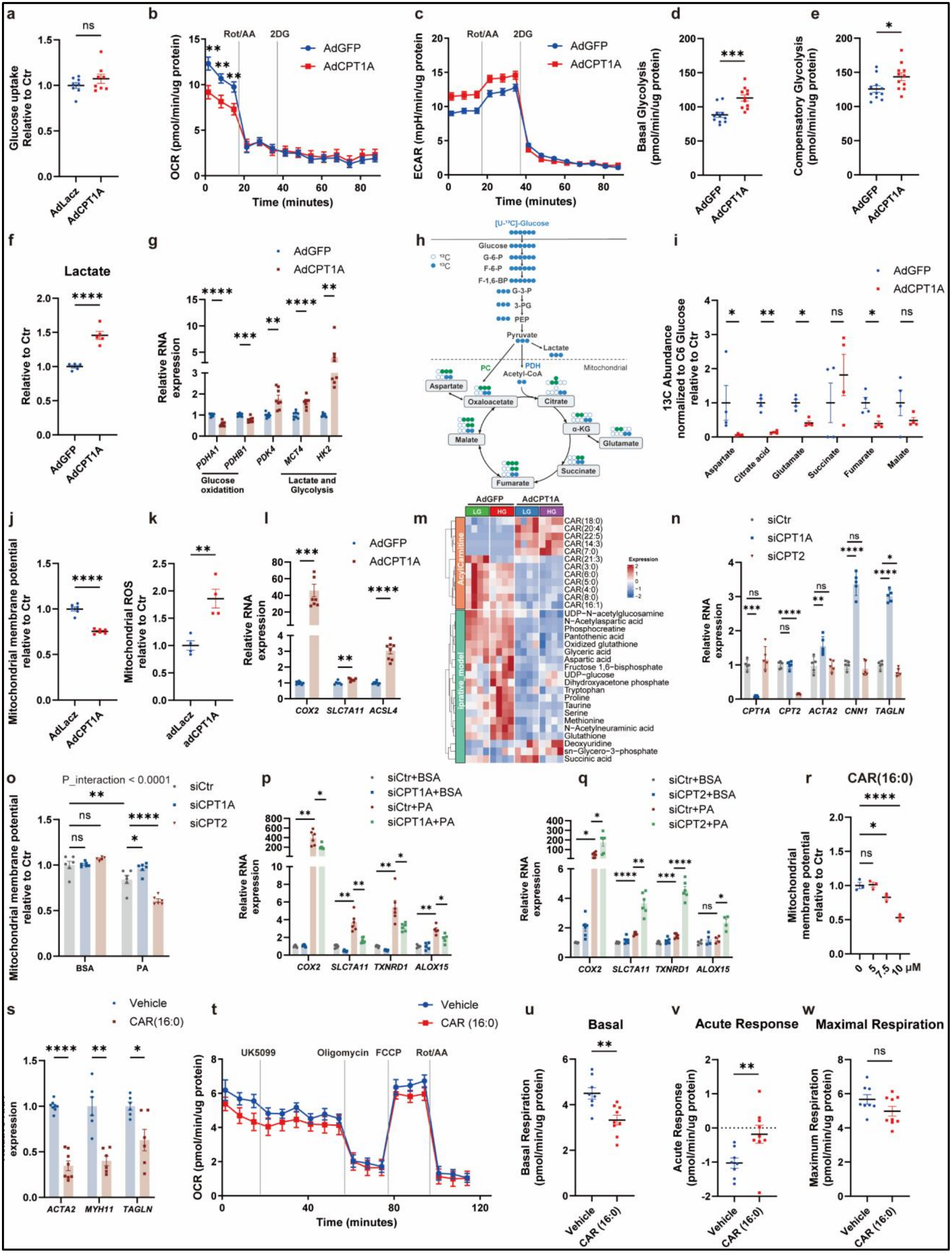
CPT1A-mediated LCAC accumulation impairs mitochondrial glucose utilization. **a**, HASMCs were transfected with adenovirus Lacz (AdLacz) or CPT1A (AdCPT1A) at 20 MOI for 20 hours in a growth medium and then refreshed with OptiMEM for another 28 hours. Glucose uptake was measured. **b-e**, HASMCs were transfected with adenovirus GFP (AdGFP) or AdCPT1A (20 MOI) for 24 hours in a growth medium and then refreshed with OptiMEM for another 24 hours. Seahorse glycolytic rate assay was performed. **b**, tracing of the oxygen consumption rate (OCR); **c**, tracing of the extracellular acidification rate (ECAR); **d**, basal glycolysis rate; **e**, compensatory glycolysis rate. **f**, HASMCs were transfected with AdGFP or AdCPT1A (20 MOI) for 20 hours in a growth medium and then refreshed with OptiMEM for another 28 hours. Intracellular lactate was measured. **g**, HASMCs were transfected with AdGFP or AdCPT1A (20 MOI) for 18-22 hours in a growth medium and then refreshed with low glucose medium (LG, 1.7mM glucose) for 48 hours (refreshed each day). Total RNA was extracted for qRT-PCR (n = 6-8/group, data from 2-3 independent experiments). **h**, Schematic illustration of [U-¹³C_6_] glucose tracing showing the incorporation of glucose-derived labeled carbons into glycolytic, and tricarboxylic acid (TCA) cycle intermediates during the first cycle turn. Within the mitochondria, blue dots indicate glucose-derived carbon flux through pyruvate dehydrogenase (PDH), whereas green dots indicate flux through pyruvate carboxylase (PC). **i**, HASMCs were transfected with AdGFP or AdCPT1A (20 MOI) for 21 hours in a growth medium and then refreshed with LG medium for another 24 hours. The cells were then refreshed with [U-¹³C₆] glucose tracing medium (10 mM [U-¹³C₆] glucose + 1% GlutaMAX) medium for another 2 hours. Whole cells were collected for metabolomics. Shown are the abundances of [U-¹³C_6_] glucose-derived TCA cycle intermediates in the AdGFP and AdCPT1A groups, normalized to [U-¹³C₆] glucose abundance. **j-k**, HASMCs were transfected with AdLacz or AdCPT1A (20 MOI) for 20 hours in a growth medium, then refreshed with OptiMEM for another 28 hours. Mitochondrial membrane potential (**j**) and mitochondrial ROS (**k**) were measured. **l**, HASMCs were transfected with AdGFP or AdCPT1A (20 MOI) for 18-22 hours in a growth medium and then refreshed with LG medium for 48 hours (refreshed each day). Total RNA was extracted for qRT-PCR (n = 6-8/group, data from 2-3 independent experiments). **m**, HASMCs were transfected with AdGFP or AdCPT1A (20 MOI) for 20 hours in a growth medium, then refreshed with OptiMEM for another 24 hours. The cells were then refreshed with LG (1.7mM glucose, 5% FBS, 1% GlutaMax) or HG (25 mM glucose, 5% FBS, 1% GlutaMax) medium for another 4 hours. Whole cells were collected for untargeted metabolomics. Shown are the significantly altered acylcarnitines (top) and metabolites identified by the iterative model (bottom) after adjustment for multiple comparisons. **n**, HASMC were transfected with siCPT1A, siCPT2, or siCtr at 16 nM for 48 hours and then refreshed with OptiMEM for another 24 hours. Total cell RNA was extracted for qRT-PCR (n = 5/group, data from 2 independent experiments). **o**, HASMCs were transfected with siCPT1A, siCPT2, or siCtr at 16 nM for 48 hours, and then treated with palmitic acid (PA, 250 μM) or vehicle for another 24 hours. Mitochondrial membrane potential was then measured. **p-q**, HASMCs were transfected with siCPT1A (**p**), siCPT2 (**q**), or siCtr at 16 nM for 48 hours, and then treated with PA (250 μM) or vehicle for another 24 hours. Total cell RNA was extracted for qRT-PCR (**p**: n = 5-6/group, data from 2-3 independent experiments; **q**: n = 6/group, data from 3 independent experiments). **r,** After 24 hours starvation, HASMCs were treated with palmitoylcarnitine [CAR(16:0)] at different doses for 2 hours. Mitochondrial membrane potential was then measured. **s,** After 24 hours starvation, HASMCs were treated with CAR(16:0) at 7.5 μM for 24 hours. Total cell RNA was extracted for qRT-PCR (n = 6/group, data from 4 independent experiments). **t-w,** HASMCs were treated with CAR(16:0) at 7.5 μM for 2 hours. Seahorse pyruvate oxidation test was performed. **t**, tracing of OCR; **u**, basal respiration rate; **v**, acute response to UK5099; **w**, maximal respiration rate. Data are presented as dots and Mean ± SEM (**a**, **d-g**, **i-l, n-s, u-w**). Statistical analyses were conducted as follows: Unpaired t-test for **a**, **b**, **d-g**, **j-k**, **s**, **u**, **w**; Unpaired t-test or Mann-Whitney U test for **i**, **l**; Unpaired t-test or Mann-Whitney U test followed by Bonferroni correction for **n**, **q**. Two-way ANOVA followed by Sidak post hoc analysis for **o**; One-way ANOVA followed by Sidak post hoc analysis for **r**; Mann-Whitney U test for **v**. *, P < 0.05; **, P < 0.01; ***, P < 0.001; ****, P < 0.0001; ns, non-significant; Rot/AA, rotenone and antimycin A; 2DG, 2-deoxy-D-glucose; LG, low glucose; HG, high glucose; PA, palmitic acid; CAR(16:0), palmitoyl-carnitine. SBP, systolic blood pressure.

Seahorse glycolytic rate assays revealed that CPT1A overexpression reduced basal mitochondrial respiration while enhancing glycolytic activity (**Figure.3b-e**), accompanied by intracellular lactate accumulation (**Figure.3f**). Consistent with this metabolic shift, CPT1A overexpression suppressed genes involved in mitochondrial pyruvate oxidation, including *PDHA1* and *PDHB*, but increased the expression of genes favoring aerobic glycolysis, including *PDK4*, solute carrier family 16 member 3 (*SLC16A3* or *MCT4*), and hexokinase 2 (*HK2*) (**Figure.3g**). To directly examine the metabolic fate of glucose, we performed [U-¹³C₆]-glucose flux tracing in GFP control and CPT1A-overexpressing HASMCs (**Figure.3h**). Following 2 hours of labelling, CPT1A overexpression did not reduce glucose-derived labeling of glycolytic intermediates and pyruvate (**Supplementary Fig.3a**) but markedly reduced glucose-derived carbon incorporation into multiple TCA-associated metabolites (**Figure.3i**), indicating impaired coupling of glycolysis to mitochondrial glucose utilization. To our surprise, despite reduced basal respiration, CPT1A overexpression did not compromise maximal respiratory capacity, arguing against a generalized impairment of mitochondrial respiratory machinery (**Supplementary Fig3.b-d**). Nevertheless, CPT1A overexpression significantly decreased mitochondrial membrane potential (**Figure.3j**), increased mitochondrial reactive oxygen species (ROS) generation (**Figure.3k**), and induced the expression of lipid stress-responsive genes, including prostaglandin-endoperoxide synthase 2 (*PTGS2 or COX2*), acyl-CoA synthetase long chain family member 4 (*ACSL4*), and cystine transporter solute carrier family 7 member 11 (*SLC7A11*) (**Figure.3l**). Untargeted metabolomic profiling further revealed substantial accumulation of long-chain acylcarnitines (LCACs), confirming an increased mitochondrial lipid burden. In contrast, metabolites associated with cellular energy homeostasis and redox balance, including ADP, phosphocreatine, and glutathione-oxidized glutathione, were reduced under both low- and high-glucose conditions (**Figure.3m**). These findings suggest that elevated CPT1A activity induces lipid-associated mitochondrial stress, thereby impairing mitochondrial glucose utilization.

CPT1A catalyzes the conversion of long-chain acyl-CoAs to LCACs at the outer mitochondrial membrane, whereas CPT2 reconverts LCACs to long-chain acyl-CoAs at the inner mitochondrial membrane for subsequent β-oxidation. To distinguish the contribution of altered fatty-acid oxidation from that of LCAC accumulation, we knocked down CPT2. Unlike CPT1A knockdown, CPT2 knockdown failed to increase VSMC contractile gene expression (**Figure.3n**). Moreover, CPT1A knockdown attenuated PA-stress responses and mitochondrial membrane potential loss (**Figure.3o, p**), whereas CPT2 knockdown exacerbated these effects (**Figure.3o, q**), implicating LCAC accumulation rather than impaired fatty acid oxidation per se in mitochondrial stress. Consistent with this interpretation, exogenous CAR(16:0) significantly reduced mitochondrial membrane potential and the expression of VSMC contractile markers (**Figure.3r-s**). We then asked whether LCACs directly impair mitochondrial glucose utilization using a seahorse pyruvate oxidation assay. Acute CAR(16:0) treatment significantly reduced basal OCR (**Figure.3t, u**). Inhibition of the mitochondrial pyruvate carrier with UK-5099 reduced OCR in vehicle-treated cells, whereas this response was diminished in CAR(16:0)-treated cells (**Figure.3t, v**). Notably, residual OCR following UK-5099 treatment was comparable between groups (**Figure.3t, w**), indicating that the CAR(16:0) preferentially impairs pyruvate mitochondrial respiration.

Collectively, these findings identify a CPT1A-LCAC axis that induces mitochondrial stress, disrupts the coupling of glycolysis to mitochondrial glucose oxidation, and compromises VSMC contractile identity.

### CPT1A-mediated metabolic reprogramming compromises acetyl-CoA availability and histone modification

Histone acetylation at contractile gene loci, particularly H3 lysine 9 acetylation (H3K9ac) and H4 lysine 5 acetylation (H4K5ac), is an epigenetic feature of differentiated VSMCs^5^. Histone acetylation is controlled by the availability of nuclear acety-CoA^16^, which is supported by mitochondrial glucose metabolism through the conversion of glucose-derived pyruvate to citrate and its subsequent utilization for cytosolic and nuclear acetyl-CoA production^17^. Given that CPT1A-LCAC axis impairs mitochondrial pyruvate utilization, we hypothesized that CPT1A-mediated metabolic reprogramming limits nuclear acetyl-CoA availability and consequently suppresses histone acetylation at VSMC contractile gene loci.

Consistent with the effects on the VSMC contractile identity, high glucose significantly increased H3K9ac and H4K5ac levels (**Figure.4a**), whereas glycolytic inhibition reduced both acetylation marks (**Figure.4b**). On the contrary, PA exposure or CPT1A overexpression reduced H3K9ac and H4K5ac levels (**Figure.4c, e**), whereas CPT1A knockdown produced the opposite effects (**Figure.4d**). Importantly, CPT1A overexpression markedly attenuated glucose-induced histone acetylation (**Figure.4f**). Using a genetically encoded fluorescent acetyl-CoA biosensor^35^, we further demonstrated that CPT1A overexpression reduced acetyl-CoA levels in the mitochondrial, cytosolic, and nuclear compartments (**Figure.4g, h**), linking decreased histone acetylation to reduced acetyl-CoA availability.

**Figure. 4:**
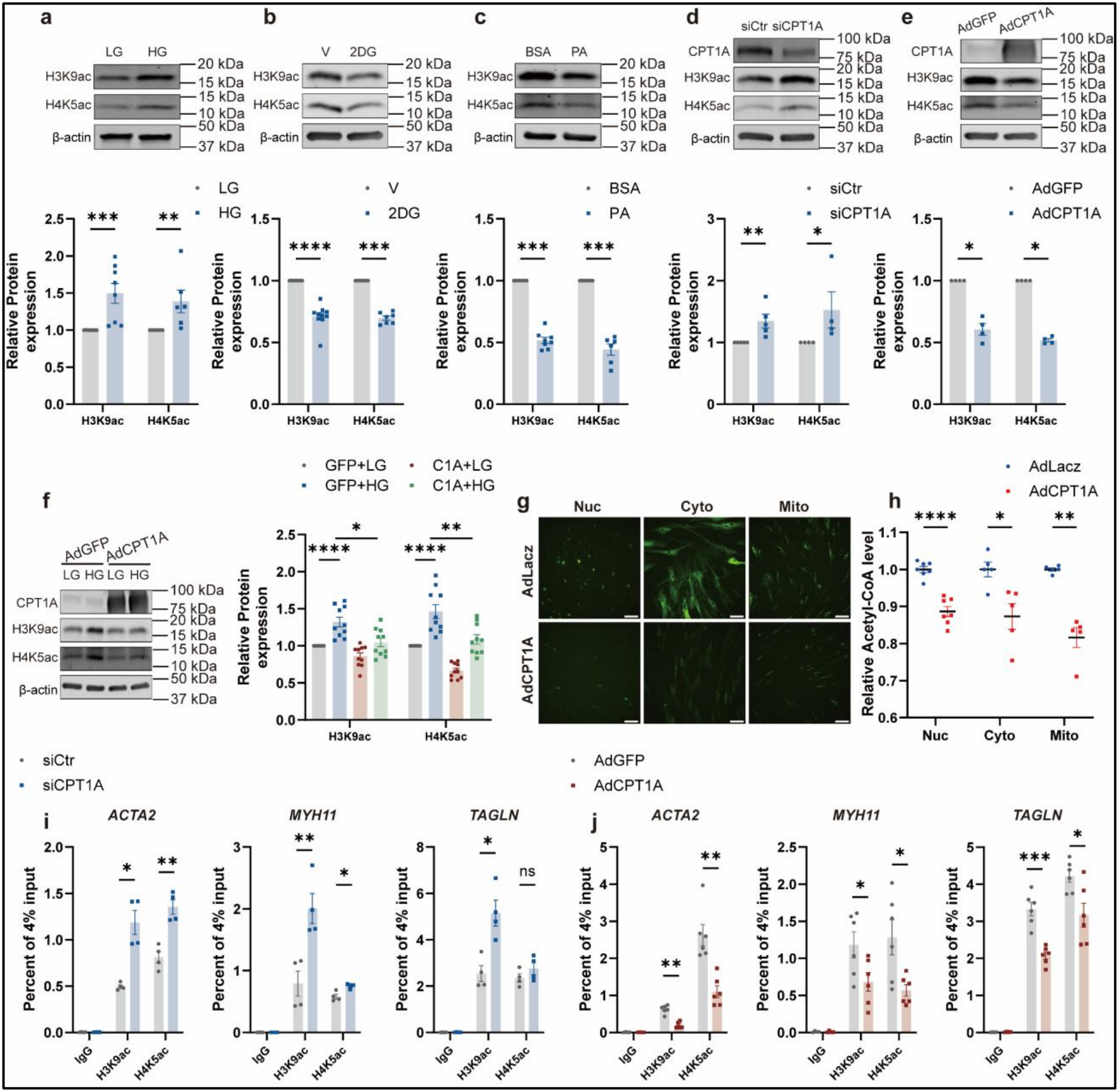
CPT1A-mediated metabolic reprogramming compromises acetyl-CoA availability and histone modification. **a-e,** Total cellular protein was extracted for Western blot analysis to assess H3K9ac and H4K5ac levels under the following treatment conditions. Each dot represents one independent experiment. **a**, HASMCs were starved in low glucose medium (LG, 1.7mM glucose) for 24 hours. The cells were then refreshed with LG or high glucose (HG, 25 mM glucose) medium for another 24 hours. Total cellular protein was extracted. **b**, HASMCs were starved in OptiMEM for 24 hours. The cells were then refreshed with OptiMEM in the presence or absence of 2-Deoxy-D-glucose (2DG, 10 mM) for another 24 hours. Total cellular protein was extracted. **c**, HASMCs were starved in OptiMEM for 24 hours. The cells were then incubated with palmitic acid (PA, 250 µM) or vehicle for another 24 hours. Total cellular protein was extracted. **d**, HASMCs were transfected with siCPT1A or siCtr at 16 nM for 48 hours in OptiMEM, which were then refreshed with OptiMEM for another 24 hours. Total cellular protein was extracted. **e**, HASMCs were transfected with adenovirus GFP (AdGFP) or CPT1A (AdCPT1A) at 20 MOI for 20 hours in a growth medium, and then refreshed with OptiMEM for another 28 hours. Total cellular protein was extracted. **f**, HASMCs were transfected with AdGFP or AdCPT1A (20 MOI) for 18-22 hours in a growth medium, and then refreshed with LG medium for another 24 hours. The cells were then refreshed with LG or HG medium for another 24 hours. Total cellular protein was extracted (quantification data from 10 independent experiments). **g-h**, HASMCs were transfected with the Acetyl-CoA biosensor (PancAce) or cpGFP controls, followed by transduction with adenovirus LacZ (AdLacZ) or AdCPT1A for 24 hours. Cells were then refreshed with growth medium and cultured for an additional 32 hours. Confocal microscopy was performed to assess acetyl-CoA levels in the nucleus, cytosol, and mitochondria. Representative fluorescence images (PancAce, **g**) and quantitative analyses (**h**) are shown. **i**, HASMCs were transfected with siCPT1A or siCtr at 16 nM for 48 hours in OptiMEM, and then refreshed with OptiMEM for another 24 hours. Chromatin immunoprecipitation followed by quantitative PCR (ChIP-qPCR) was performed to determine the enrichment of H3K9ac and H4K5ac at VSMC contractile gene loci. **j**, HASMCs were transfected with AdGFP or AdCPT1A (20 MOI) for 20 hours in a growth medium, and then refreshed with OptiMEM for another 32 hours. ChIP-qPCR was performed to determine the enrichment of H3K9ac and H4K5ac at VSMC contractile gene loci. Data are presented as dots and Mean ± SEM. Statistical analyses were conducted as follows: Mann-Whitney U test for **a-f**; Unpaired t-test or Mann-Whitney U test for **h-j**. *, P < 0.05; **, P < 0.01; ***, P < 0.001; ****, P < 0.0001; ns, non-significant; LG, low glucose; HG, high glucose; 2DG, 2-deoxy-D-glucose; PA, palmitic acid; Nuc, nucleus; Cyto, cytosol; Mito, mitochondria. Scale bars=100 µm in **g**.

To determine whether these epigenetic alterations occur at VSMC contractile gene loci, we performed chromatin Immunoprecipitation followed by quantitative PCR (ChIP-qPCR. CPT1A knockdown enhanced H3K9ac and H4K5ac enrichment at the promoter regions of VSMC contractile genes (**Figure.4i**), whereas CPT1A overexpression reduced their enrichment (**Figure.4j**). These findings link CPT1A-dependent metabolic reprogramming to reduced nuclear acetyl-CoA availability and diminished histone acetylation at VSMC contractile gene loci, revealing a potential metabolic-epigenetic mechanism underlying the loss of VSMC contractile identity.

### Dysregulation of the CPT1A-LCAC axis contributes to AAA pathogenesis

Having established the metabolic and epigenetic consequences of CPT1A-mediated LCAC accumulation in VSMC, we next investigated the relevance of CPT1A-LCAC axis to AAA pathogenesis. In experimental AAA, aortic *Cpt1a* expression was positively correlated with aneurysm severity, whereas *Cpt2* showed an inverse correlation (**Figure.5a)**. Increased *Cpt1a* expression in the diseased aortas was further confirmed in two independent hyperlipidemic AAA models (**Figure.5b, c)**. Similarly, human AAA tissues exhibited increased CPT1A expression compared with proximal non-aneurysmal aortic tissues^36^ (**Figure.5d**), with immunofluorescence staining revealing increased CPT1A protein abundance in the medial layer (**Figure.5e, Supplementary Fig.4**).

**Figure. 5:**
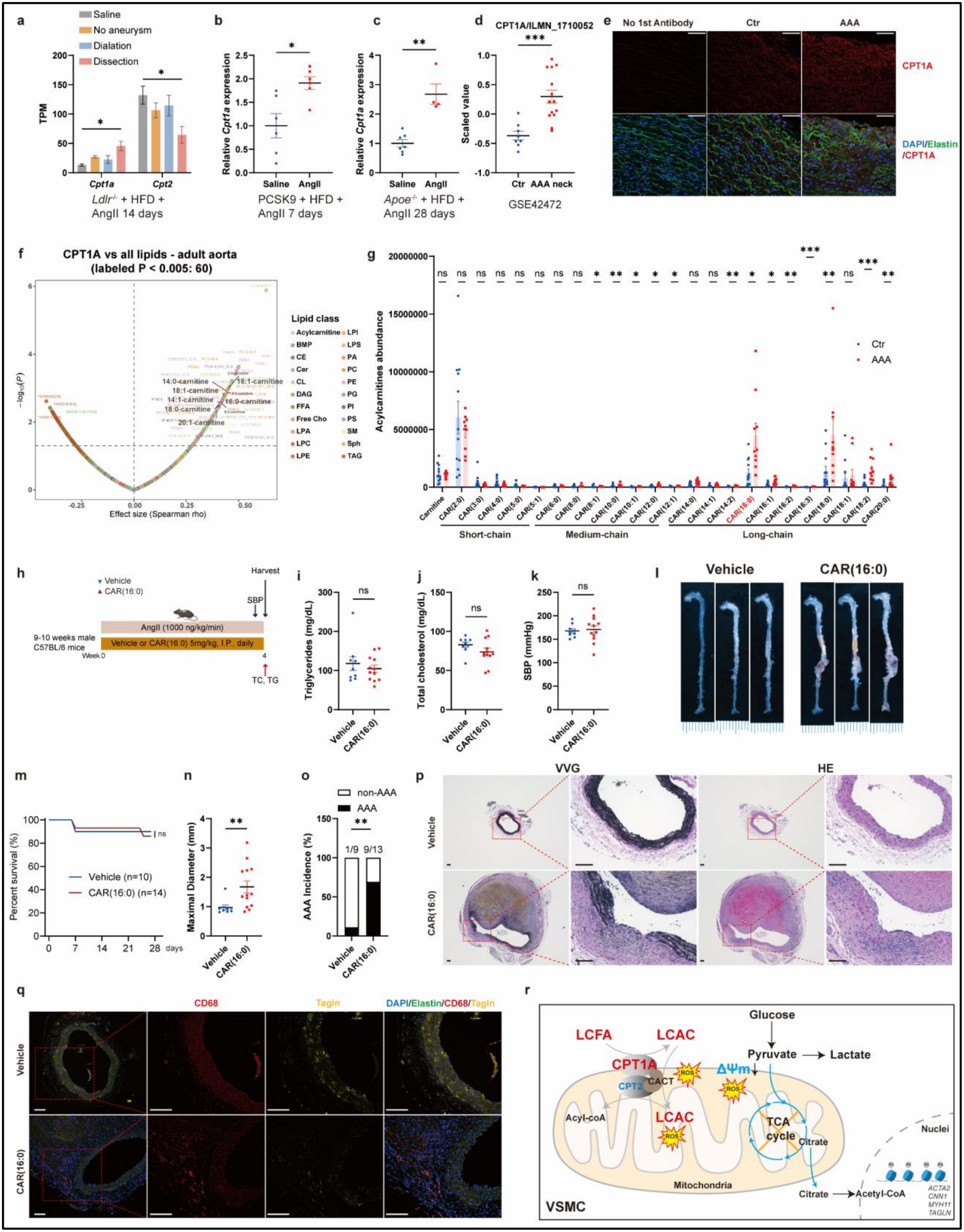
Dysregulation of the CPT1A-LCAC axis contributes to AAA pathogenesis. **a**, Expression of *Cpt1a* and *Cpt2* (transcripts per million) in the suprarenal abdominal aorta (SAAs) from *Ldlr*^-/-^ mice with high fat diet (HFD) + AngII induced abdominal aortic aneurysm (AAA) showing different disease severity, as we previously described^32^. **b**, Expression of *Cpt1a* in the SAAs from C57BL/6 mice with PCSK9 + HFD + AngII (7 day) induced AAA compared with saline control. **c**, Expression of *Cpt1a* in SAA from *Apoe*^-/-^ mice subjected to HFD and AngII infusion for 28 days to induce AAA, compared with saline-infused controls. **d**, Expression of the *CPT1A* probe between human AAA neck and control aorta from GSE47472 microarray study^36^. **e**, Representative immunofluorescence images of CPT1A staining in non-aneurysmal control aortas and AAA tissues from human patients. **f**, Correlation between CPT1A protein levels and all lipid related metabolites levels using paired proteomic, lipidomic data from 51 adult donors^37^. **g**, Untargeted metabolomics to detect the level of acylcarnitines in human AAA tissues and control abdominal aortas. **h**, Schematic illustration of the experimental design to investigate the effects of palmitoylcarnitine [CAR(16:0)] administration on AngII-induced AAA development in C57BL/6 mice. Plasma samples were collected on day 28 and subjected to analytical chemistry to measure triglycerides (TG, **i**) and total cholesterol (TC, **j**). **k**, Systolic blood pressure. **l**, Representative aorta of vehicle or CAR(16:0) treated mice after 4 weeks of AngII infusion. **m**, Survival curve during 4 weeks of AngII infusion. **n**, Maximal suprarenal abdominal aortic diameter. **o**, AAA incidence. **p**, Representative Verhoeff-Van Gieson (VVG) and H&E staining of suprarenal abdominal aorta sections. **q**, CD68 (cluster of differentiation 68) and vascular smooth muscle contractile marker TAGLN (Transgelin) staining of the suprarenal abdominal aorta sections. **r**, Schematic illustration of the proposed role of the fatty acid–CPT1A–LCAC axis in regulating VSMC metabolic remodeling and dedifferentiation: Glucose-derived acetyl-CoA serves as a major source of acetyl groups for histone acetylation at VSMC contractile gene loci. Activation of the fatty acid–CPT1A–LCAC axis induces mitochondrial stress and impairs mitochondrial glucose utilization, thereby reducing nuclear acetyl-CoA availability and promoting VSMC dedifferentiation. Data are presented as dots and Mean ± SEM (**b-d**, **g**, **i-k, n**). Statistical analyses were conducted as follows: Unpaired t-test for **a**, **b**, **d**, **i-k**; Mann-Whitney U test for **c**; Unpaired t-test or Mann-Whitney U test for **g**, **n**; Log-rank test for **l**; Chi-Square test for **o**. *, P < 0.05; **, P < 0.01; ***, P < 0.001; ns, non-significant; Ldlr, low-density lipoprotein receptor; PCSK9, proprotein convertase subtilisin/kexin type 9; CAR(16:0), palmitoyl-carnitine; SBP, systolic blood pressure; LCFA, long-chain fatty acids; LCAC, long-chain acylcarnitines; CACT, carnitine-acylcarnitine translocase. Scale bars=50 µm in **e**, 1 mm (each interval) in **l,** 100 µm in **p-q**.

By reanalyzing paired lipidomic and proteomic data from 51 adult human aortas^37^, we found that aortic CPT1A protein abundance was positively correlated with remodeled lipids, including LCACs, phosphatidylethanolamine (PE), phosphatidylcholine (PC), and phosphatidylinositol (PI), but negatively correlated with neutral lipids levels (**Figure.5f**, **Supplementary Table 9**). Direct metabolomic profiling of human AAA tissues further revealed selective accumulation of LCACs, but not short-chain acylcarnitines (**Figure.5g**), implicating dysregulation of the CPT1A-LCAC axis in AAA pathogenesis.

To determine whether increased LCAC exposure promotes AAA development, we chronically administered a low dose (5 mg/kg/day) of CAR(16:0) to C57BL/6 mice during AngII infusion (**Figure.5h**). CAR(16:0) administration did not affect plasma triglycerides or total cholesterol levels or blood pressure (**Figure.5i-k**). Consistent with literatures^38^, AngII infusion alone produced a relatively low incidence of AAA in wild-type mice. CAR(16:0) administration significantly increased maximal aortic diameter (**Figure.5l, n**) and AAA incidence (69% versus 11% in vehicle-treated mice, **Figure.5o**), with no effect on the survival rate (**Figure.5m**). These changes were accompanied by exacerbated elastin degradation, increased inflammatory cell infiltration, and reduced VSMC contractile marker expression (**Figure.5p, q**). Together, these findings supported a pathogenic role for the CPT1A-LCAC axis in AAA development (**Figure.5r**), linking aberrant lipid metabolism to the loss of VSMC contractile identity and aortic wall degeneration.

### VSMC-specific *Cpt1a* deletion preserves mitochondrial metabolic programs and contractile identity during AAA development

To investigate the role of CPT1A in VSMC phenotypic modulation in vivo, we performed single-cell RNA sequencing (scRNA-seq) of suprarenal abdominal aortas (SAAs) from VSMC-specific *Cpt1a* knockout (KO) mice on an *Apoe*-deficient background (*Cpt1a*^SMKO^/*Apoe*^-/-^) and Cre-negative littermate controls (*Cpt1a*^f/f^/*Apoe*^-/-^). VSMC-specific *Cpt1a* deletion was induced by tamoxifen using our recently developed *Myh11*-CreER^T^^2-P2A^ mouse model^39^, and a high-fat diet was initiated one week before AngII infusion (**Supplementary Fig.5a**). Efficient CPT1A deletion was confirmed in the medial layer of thoracic aorta two weeks after tamoxifen administration (**Supplementary Fig.5b**). Because advanced dissecting aneurysms contain extensive inflammatory cell infiltration which will lead to unsatisfied VSMC capture, we administrated a relatively low dose of AngII (750 ng/kg/min) for 10 days to harvest the aortas at an early stage of AAA. Only nondissected aortas with normal or dilated morphology were included for scRNA-seq.

Single-cell transcriptomic analysis revealed that VSMC-specific *Cpt1a* deletion increased proportions of VSMCs (75.8% versus 62.5%) and endothelial cells (3.3% versus 2.2%), accompanied by decreased proportions of fibroblasts (13.4% versus 20.1%) and macrophages (4.3% versus 10.4%) (**Supplementary Fig.5c, d**). Differentially expressed gene (DEG) analysis confirmed that *Cpt1a* expression was selectively reduced in VSMCs but not in other major cell populations (**Supplementary Fig.5e**).

Further analysis of the VSMC populations identified three distinct clusters (**Supplementary Fig.5f**). Clusters 0 and 3 represented classical contractile VSMCs characterized by high expressions of *Tagln*, *Acta2,* and *Myh11*, whereas cluster 1 represented a dedifferentiated VSMC population characterized by reduced expression of contractile markers and increased expression of osteoblast-/fibroblast-like and inflammatory genes (**Supplementary Fig.5g and Supplementary Table 10**). Notably, dedifferentiated VSMCs displayed markedly reduced mitochondrial metabolic programs, including pyruvate utilization, TCA cycle, oxidative phosphorylation (OXPHOS), and fatty acid β-oxidation; whereas aerobic glycolysis, lipid stress, and oxidative stress were upregulated (**Supplementary Fig.5g**). This metabolic signature closely resembled the CPT1A-mediated metabolic reprogramming observed in cultured HASMCs. Importantly, VSMC-specific *Cpt1a*-deletion reduced the relative abundance of metabolically dysregulated, dedifferentiated VSMCs while increased contractile VSMCs (**Supplementary Fig.5h**). Consistently, DEG analysis of the whole VSMC population revealed increased expression of contractile markers and decreased expression of synthetic markers (**Supplementary Fig.5i**, **Supplementary Table 11**). Pathway enrichment analysis further demonstrated that the upregulated genes in *Cpt1a-depleted* VSMC were involved in mitochondrial metabolic and contractile programs, whereas downregulated genes were mainly involved in cell migration, ECM remodeling, and proliferation (**Supplementary Fig.5j-k**). Together, these results prove that VSMC-specific *Cpt1a* deletion preserves mitochondrial metabolic programs and contractile VSMC identity during AAA development, supporting an in vivo role for CPT1A-mediated metabolic reprogramming in VSMC phenotypic modulation.

### VSMC-specific *Cpt1a* deletion protects against AAA Development

Given the preservation of mitochondrial metabolic programs and VSMC contractile identity following *Cpt1a*-deletion, we next investigated whether VSMC-specific *Cpt1a* deletion could protect against AAA development. Our recently developed endogenous *Myh11*-driven Cre mouse model enabled us to evaluate the effects of VSMC-specific *Cpt1a* deletion in both male and female mice^39^. Under basal conditions, after five weeks of high-fat diet feeding, VSMC-specific *Cpt1a* depletion did not significant affect circulating lipid profiles, blood glucose, body weight, systolic blood, or maximal abdominal aortic diameter in either sex (**Supplementary Fig.6**). We then induced AAA by AngII infusion (1000 ng/kg/min) for 4 weeks (**Figure.6a**). In male mice, VSMC-specific *Cpt1a* deletion did not significantly affect circulating lipid profiles, body weight, systolic blood pressure, or survival (**Figure.6b-f**). Whereas control mice developed substantial aortic dilation with an AAA incidence of 86% (**Figure.6g-i**), VSMC-specific *Cpt1a* deletion mice exhibited a markedly reduced maximal aortic diameter and incidence (**Figure.6g-i**). Histological analysis further revealed that VSMC-specific *Cpt1a* deletion markedly attenuated elastic fiber degradation and inflammatory cell infiltration (**Figure.6j**).

**Figure. 6:**
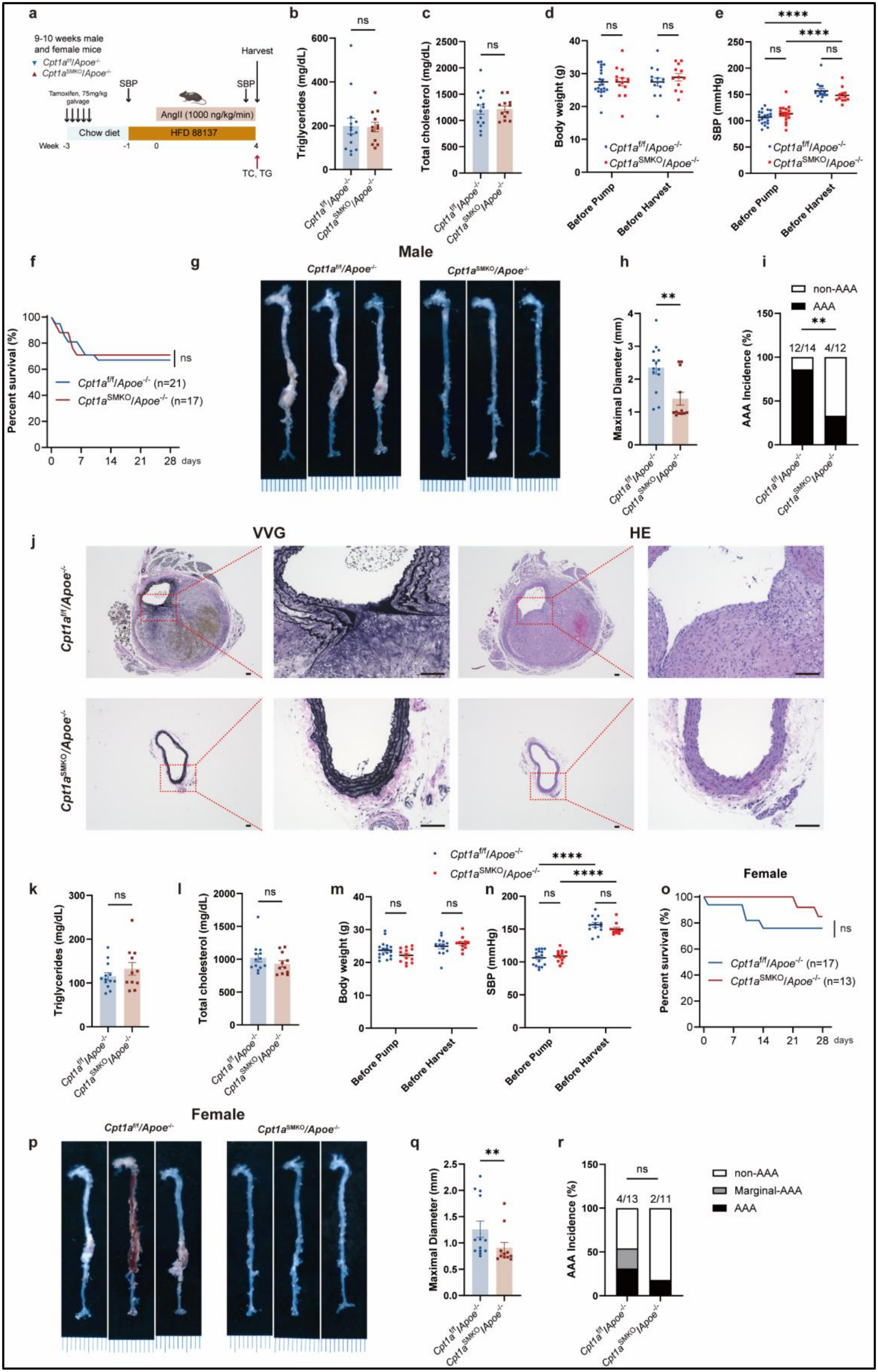
VSMC-specific *Cpt1a* deletion protects against AAA Development. **a**, Schematic design to investigate the effects of vascular smooth muscle cell (VSMC)-specific *Cpt1a* deletion on AngII-induced abdominal aortic aneurysm (AAA) development in *Apoe*^-/-^ mice. Plasma samples were collected and subjected analytical chemistry. **b**-**c**, Plasma triglycerides (TG) (**b**) and total cholesterol (TC) (**c**) in male mice. **d-e**, Body weight (**d**) and systolic blood pressure (SBP) (**e**) measured before AngII infusion and before tissue harvest in male mice. **f**, Survival curves of male mice during 4 weeks of AngII infusion. **g**, Representative aorta of *Cpt1a*^f/f^/*Apoe*^-/-^ and *Cpt1a*^SMKO^/*Apoe*^-/-^ male mice after 4 weeks of AngII infusion. **h**, Maximal suprarenal abdominal aortic diameter in male mice. **i**, AAA incidence in male mice. **j**, Representative Verhoeff-Van Gieson (VVG) and H&E staining of suprarenal abdominal aorta sections. **k-n,** Plasma TG (**k**), TC (**l**), body weight (**m**), and SBP (**n**) in female *Cpt1a*^f/f^/*Apoe*^-/-^ and *Cpt1a*^SMKO^/*Apoe*^-/-^ mice. **o**, Survival curves of female mice during 4 weeks of AngII infusion. **p,** Representative aorta of *Cpt1a*^f/f^/*Apoe*^-/-^ and *Cpt1a*^SMKO^/*Apoe*^-/-^ female mice after 4 weeks of AngII infusion. **q**, Maximal suprarenal abdominal aortic diameter in female mice. **r**, AAA incidence in female mice (the marginal AAA with maximal diameter between 1.05 mm and 1.2 mm was not included in the statistical test). Data are presented as dots and Mean ± SEM (**b-e**, **h**, **k-n, q**). Statistical analyses were conducted as follows: Mann-Whitney U test for **b**, **e**, **h**, **n**, **q**; Unpaired t-test for **c**, **k-l**; Two-way ANOVA followed by Sidak post hoc analysis for **d**, **m**; Log-rank test for **f**, **o**; Chi-Squared test for **i**, **r**. **, P < 0.01; ****, P < 0.0001; ns, non-significant; TG, triglycerides; TC, total cholesterol; SBP, systolic blood pressure. Scale bars=1 mm (each interval) in **g** and **p,** 100 µm in **j**.

Similarly, VSMC-specific *Cpt1a* deletion did not significantly affect systemic metabolic or physiological parameters or survival in female mice (**Figure.6k-o**). Consistent with previous observations^11, 38^, female mice were less susceptible to AngII-induced AAA than male mice (**Figure.6q, r**). Using a maximal aortic diameter threshold of 1.2 mm, AAA developed in 31% (4 of 13) of female control mice, with additional three female mice exhibiting moderate aortic dilation (≥ 1.05 mm, corresponding to an approximately 50% increase from normal female animals) (**Figure.6q, r**). VSMC-specific *Cpt1a* deletion reduced maximal aortic diameter (**Figure.6p-q**), with only two of 11 female knockout mice developing AAA and none exhibiting moderate aortic dilation (**Figure.6p, r**).

To independently validate these findings, we generated mice with VSMC-specific *Cpt1a* deletion using the widely used Myh11-CreERT2 transgenic line, which permits inducible gene deletion exclusively in male mice because of its Y chromosome-linked transgene (**Supplementary Fig.7a**)^40^. Consistently, *Cpt1a* deletion reduced maximal aortic diameter and AAA incidence (58.3% versus 93.3% in controls) without significantly affecting systemic metabolism, or physiological parameters, or survival (**Supplementary Fig.7b-i**). Taken together, these findings demonstrate that VSMC-specific *Cpt1a* deletion protects against experimental AAA development in both sexes, without detectable alterations in systemic metabolism.

## Discussion

In this study, we identity the CPT1A-LCAC axis as a metabolic regulator of VSMC identity and AAA development, providing mechanistic insights into the paradoxical inverse association between diabetes and AAA. By integrating human genetic and multi-omics analyses with cellular metabolic perturbations and VSMC-specific genetic manipulation, we demonstrate that CPT1A-dependent glucose-fatty acid metabolic reprogramming plays a critical role in regulating VSMC phenotypic identity and AAA development. Our MR analyses revealed opposing associations of genetically predicted circulating glucose and fatty acid levels with AAA risk, consistent with the accumulation of LCFAs and depletion of glycolytic intermediates and acetyl-CoA in human AAA tissues. Furthermore, both human diabetic AAA tissues and aortas from experimentally hyperglycemic mice displayed reduced inflammatory responses and preserved VSMC contractile identity, suggesting that glucose-fatty acid metabolic balance is an important determinant of aortic wall homeostasis. Mechanistically, increased glucose availability supports VSMC contractile identity, whereas excessive fatty acid exposure promotes VSMC dedifferentiation. Increased CPT1A expression promotes LCAC accumulation and disrupts the coupling of glycolysis to mitochondrial pyruvate utilization, accompanied by reduced nuclear acetyl-CoA availability and histone acetylation at VSMC contractile gene loci. The pathological relevance of this metabolic-epigenetic axis is supported by the increased CPT1A expression and LCAC accumulation in human AAA tissues, the exacerbation of experimental AAA by exogenous LCAC administration, and the protection against AAA conferred by VSMC-specific *Cpt1a* deletion. Together, these findings establish a mechanistic link between dysregulated fatty acid metabolism, impaired mitochondrial glucose utilization, glucose-dependent epigenetic regulation, and VSMC dysfunction in AAA development.

VSMCs exhibit high rates of glycolysis and lactate production even under aerobic conditions^41^, yet glycolysis and mitochondrial glucose oxidation appear to serve distinct functions^42^. Classical studies have demonstrated that mitochondrial oxidative metabolism is preferentially coupled to contractile energy requirements^41, 43^. In contrast, PDGF-induced VSMC phenotypic switching is accompanied by enhanced glycolysis and impaired glucose oxidation^44, 45^, a metabolic shift implicated in multiple vascular diseases^9^. For instance, increased PDK4 expression impaired mitochondrial glucose oxidation in VSMC and promoted AAA^46^ and atherosclerosis^10^, whereas increased lactate production promotes VSMC phenotypic switch and accelerates aortic aneurysm and dissection^47^. Extending these observations, our scRNA-seq analysis revealed impaired mitochondrial glucose oxidation in dedifferentiated VSMCs during AAA development. This metabolic state resembles the phenotype observed in CPT1A-overexpressed HASMCs, which exhibited reduced incorporation of glucose-derived carbon into TCA cycle intermediates, accompanied by increased lactate accumulation and decreased nuclear acetyl-CoA availability and histone acetylation. Notably, both TGF-β and CPT1A knockdown enhanced glycolysis while maintaining VSMC differentiation. These findings suggest that the coupling of glycolysis and mitochondrial glucose utilization, rather than glycolytic activity alone, is important for preserving VSMC contractile identity.

The reciprocal regulation of glucose and fatty acid oxidation is classically described by the Randle cycle (glucose-fatty acid cycle)^20^. CPT1, the rate-limiting enzyme for mitochondrial long chain fatty acid import, occupies a central position in this metabolic interplay. Increased glucose oxidation can suppress CPT1 activity through malonyl-CoA production, whereas fatty acid oxidation can inhibit mitochondrial glucose oxidation through acetyl-CoA- and NADH-dependent regulation of the PDH complex^20^. *Cpt1a* deficiency enhances glucose-driven mitochondrial oxidative phosphorylation in hematopoietic stem cells^28^ and facilitates pyruvate oxidation in astrocytes^48^. Consistent with these studies, CPT1A knockdown enhanced glucose utilization in VSMCs. Notably, the opposite effects of CPT2 and CPT1 knockdown indicate that the detrimental consequences of dysregulated metabolism cannot be attributed simply to increased fatty acid oxidation. Instead, they highlight the importance of maintaining a balance between fatty acid availability and mitochondrial oxidative capacity, as disruption of this balance may promote LCAC accumulation. Our findings build upon the classic concept by implicating the accumulation of fatty acid metabolic intermediates, particularly LCAC, rather than increased fatty acid oxidation per se, in the suppression of mitochondrial glucose utilization. Consistent with this interpretation, dedifferentiated VSMCs in AAA exhibited suppression of mitochondrial glucose oxidative metabolic programs. VSMC-specific *Cpt1a* deletion attenuated the metabolic alteration while preserving VSMC contractile identity. Supporting our observations, previous metabolomic studies have reported the secretion of CAR(16:0) and CAR(18:0) by human AAA walls^49^ and their accumulation in the plasma of patients with AAA^50, 51^ and of mice with AngII-induced AAA^52^. Our previous work also identified VSMC mitochondrial dysfunction as key drivers of AAA initiation and progression^32^. Together, these findings implicate CPT1A-LCAC induced mitochondrial stress as a key determinant of metabolic reprogramming and VSMC phenotypic regulation. Larger clinical cohorts are needed to validate the elevation of circulating LCAC levels in patients with AAA and assess their potential diagnostic and prognostic value.

TGFβ signaling is a central regulator of VSMC differentiation, and disruption of VSMC TGFβ signaling in the setting of hyperlipidemia promotes aortic aneurysm formation^33^. Consistent with previous evidence linking TGFβ signaling to glucose utilization in VSMC^10^, we found that TGFβ activated glucose metabolic programs while suppressing fatty acid metabolic programs. Conversely, glycolytic inhibition, excessive fatty acid exposure, or CPT1A overexpression impaired the TGFβ-induced VSMC contractile gene expression, suggesting that the pro-differentiation effects of TGFβ depend on a metabolic state favoring glucose utilization. Canonical TGFβ signaling promotes VSMC differentiation through SMAD2/3 phosphorylation and nuclear translocation, where activated SMAD complexes cooperate with the SRF-MYOCD transcriptional machinery to induce contractile gene expression^53^. Our findings suggest that metabolic regulation of histone acetylation may complement this canonical pathway by maintaining a permissive chromatin environment at VSMC contractile gene loci. Indeed, glycolytic inhibition or excess fatty acid exposure reduced histone acetylation and compromised VSMC dedifferentiation. Given that glucose-derived carbon is an important source of nuclear acetyl-CoA for histone acetylation^17^, impaired mitochondrial glucose utilization may limit the availability of acetyl-CoA required to maintain the contractile chromatin landscape. Supporting this concept, CPT1A overexpression reduced mitochondrial glucose utilization, nuclear acetyl-CoA availability, and both global and promoter-specific histone acetylation, whereas CPT1A knockdown enhanced histone acetylation at VSMC contractile gene loci. These coordinated observations support a metabolic-epigenetic mechanism through which CPT1A-dependent substrate utilization influences VSMC identity.

Interestingly, recent lipidomic analyses have revealed distinct patterns of lipid accumulation in AAA and atherosclerosis, with predominant accumulation of neutral lipids in atherosclerotic aortas and remodeled lipid species in AAA aortas^54^, underscoring disease-specific consequences of lipid metabolic dysregulation. By reanalyzing a recently published human aortic dataset with paired proteomic and lipidomic profiles^37^, we found that in adult human aorta, CPT1A protein abundance was positively associated with the AAA-related lipid species, including acylcarnitines, phosphatidylethanolamines, phosphatidylcholines, and phosphatidylinositol, but negatively associated with atherosclerosis-associated neutral lipids, including triacyclglycerols and diacylglycerols. Notably, VSMC-specific *Cpt1a* deletion conferred only modest protective effect against experimental atherosclerosis (data not shown), in contrast to its pronounced protective effects against AAA. These findings suggest that CPT1A-dependent lipid metabolism may be disease-specific and highlight the particular relevance of CPT1A-LCAC axis to AAA pathology.

Several limitations should be acknowledged. First, although our findings implicate CPT1A-dependent LCAC accumulation as a regulator of mitochondrial glucose utilization, the precise mechanism underlying LCAC-induced mitochondrial dysfunction remains unresolved. Given the amphipathic properties of LCACs, their effects may involve direct perturbation of mitochondrial membranes or altered function of membrane-associated proteins^55^. Second, although CPT1A overexpression reduced nuclear acetyl-CoA availability and histone acetylation, we did not directly trace glucose-derived carbon into nuclear acetyl-CoA or histone acetylation. Acetyl-CoA is a vulnerable metabolite whose abundance can be affected by sample processing and metabolite extraction, making accurate compartment-specific quantification technically challenging^35^. To minimize potential artifacts associated with metabolites extraction, we employed a genetically encoded fluorescent acetyl-CoA biosensor to monitor acetyl-CoA availability in living cells^35^. Nevertheless, future isotope-tracing studies are needed to establish the contribution of glucose-derived carbon to nuclear acetyl-CoA and histone acetylation. Third, we did not directly rescue CPT1A-dependent changes in VSMC identity by restoring nuclear acetyl-CoA availability. Although supplementation with citrate or acetate may provide potential approaches, their pleiotropic metabolic effects complicate mechanistic interpretation^56^. Fourth, STZ-induced hyperglycemia does not fully reproduce the metabolic complexity of human type 2 diabetes, and the effects of altered insulin and systemic lipid metabolism cannot be excluded. However, a recent study demonstrated that STZ-induced hyperglycemia and fructose-induced insulin resistance exerted opposing effects on experimental AAA development, which supported the glucose-centered hypothesis^57^. Finally, although VSMC-specific *Cpt1a* deletion protected against experimental AAA, systemic CPT1A inhibition may have undesirable consequences because of the essential metabolic functions of CPT1A in multiple cell types^58, 59^. Indeed, pharmacological CPT1 inhibition with etomoxir has been reported to exacerbate elastase-induced AAA by causing immune cell dysfunction^60^. The off targets of available CPT1 inhibitors further limited its translational utility^61^. Future studies should therefore evaluate whether selective targeting CPT1A-dependent LCAC accumulation in aneurysmal VSMC can preserve vascular protection while minimizing systemic metabolic effects. Such strategies may include VSMC-targeted delivery of CPT1A-selective inhibitors or nucleic acid-based strategies, although their efficacy and safety remain to be established.

Together with evidence from human AAA tissues and the protective effects of VSMC-specific *Cpt1a* deletion, our study identifies CPT1A-dependent fatty acid-glucose metabolic reprogramming as an important regulator of VSMC contractile identity and AAA development. Aberrant activation of the CPT1A-LCAC axis uncouples glycolysis from mitochondrial glucose utilization and disrupts the metabolic-epigenetic control of VSMC differentiation. Targeting pathological CPT1A-LCAC metabolism in VSMCs may represent a potential therapeutic strategy for AAA.

## Acknowledgement

The authors thank Dr. Kachman Maureen in the University of Michigan Metabolomics Core for thoughtful discussions and help on the metabolomics study. The authors thank Dr. Chen Zhang, Dr. Yanming Li, and Dr. Ying H. Shen in Baylor College of Medicine for technical support on single cell isolations.

## Data availability

All genetic data used in this study were obtained from publicly available consortiums. Human AAA RNA-seq data is part of the ongoing Cardiovascular Health Improvement Project (CHIP) and will not be made publicly available this time. Other bulk RNA-seq and single cell RNA-seq original data generated during this study will be deposited in a publicly accessible database upon acceptance of the manuscript.

