## Supplementary methods, Figures, and tables for "Glucose-Fatty Acid Metabolic Crosstalk Shapes Vascular Smooth Muscle Cell Identity and Abdominal Aortic Aneurysm"

### SUPPLEMENTAL MATERIAL

#### Supplementary Methods

##### Causal effects of circulating glucose and fatty acid levels on AAA risk

Two sample Mendelian randomization (MR) analysis was performed as we previously did[1]. Briefly, the summary statistics of genome-wide association study (GWAS) on circulating glucose levels and total fatty acid levels were retrieved from a recently published study[2], which conducted GWAS analysis on 249 circulating metabolic traits in the Estonian Biobank and the UK Biobank in up to 619,372 individuals. Single-nucleotide polymorphisms (SNPs) at genome-wide significance ($P < 5 \times 10^{-8}$) were selected and clumped to ascertain independence (r2 < 0.001, kb = 10,000). Next, associations of the selected variants with AAA were retrieved from our previously conducted large-scale GWAS meta-analysis involving 39,221 individuals with AAA and >1 million controls[3].The inverse variance weighted (IVW) MR was used as the primary method[4], which provided the highest precision. MR-Egger analysis and weighted median-based regression were performed as sensitivity analyses[5] to address potential pleiotropy.

##### Materials and reagents

Antibodies against CPT1A (Cat: ab128568), smooth muscle α-actin (Cat: ab5694), calponin 1 (Cat: ab46794), and TAGLN (Cat: ab14106) were purchased from Abcam. Antibody against smoothelin (Cat: A6745) was purchased from Abclonal. Antibody against CPT1A (Cat: 15184-1-AP) was also purchased from Proteintech. Antibody against β-actin (Cat: 3700), acetyl-histone H3 (Lys9) (H3K9ac, Cat: 9649), acetyl-histone H4 (Lys5) (H4K5ac, Cat: 8647), and rabbit IgG (Cat: 2729) were purchased from Cell Signaling Technology. Antimycin A (Cat: 33357) was purchased from Cell Signaling Technology. Angiotensin II (AngII, Cat: 4006473) was purchased from Bachem. Recombinant human TGF-beta 1 (Cat:7754-BH-100) was purchased from R&D Systems. Bovine serum albumin (BSA, Cat: A7030-100G) and palmitic acid were purchased from Sigma (Cat: P0500). Palmitoyl-L-carnitine was purchased from Cayman (Cat: 26553) and BenchChem (Cat: 18877-64-0). 2-deoxy-D-Glucose (Cat: 14325) and etomoxir (Cat: 11969) were bought from Cayman. D-Glucose-$^{13}C_6$ (Cat: HY-B0389A), FCCP (Cat: HY-100410), UK-5099 (Cat: HY-15475), Oligomycin (Cat: HY-N6782), and Rotenone (Cat: HY-B1756) were bought from MedChemExpress. $^{14}C$-palmitic acid was purchased from PerkinElmer. CPT1A siRNA (Assay ID: 10657), CPT2 siRNA (Assay ID: 110589), and siRNA control were obtained from Invitrogen. Additional materials used for specific experiments but not listed here are described in the corresponding Methods sections.

##### Human samples

Human AAA tissues were obtained from the Cardiovascular Health Improvement Project (CHIP) at University of Michigan, in which the aorta samples were collected from patients who underwent open surgical repair of aortic aneurysm, and informed consent was obtained from study participants. The use of human tissue samples was approved by the Institutional Review Board (HUM00052866, HUM0077616, HUM00117884). Non-aneurysmal abdominal aortic tissues were obtained from donors at the University of Michigan or Donor Network West (https://www.donornetworkwest.org/). The clinical information of patients and donors is detailed in **Supplementary Table 1**.

#### Animal preparation

C57BL/6J mice (Stock No: 000664), human APOC3 transgenic (hAPOC3 Tg, Stock No: 006907) mice, *Apoe*$^{-/-}$ mice (Stock No: 002052), *Cpt1a*$^{fl/fl}$ mice (Stock No: 032778), *Myh11*-CreER$^{T2}$ (Y chromosome, Stock No: 019079), were purchased from Jackson Laboratory. *Myh11*-CreER$^{T2}$ Cre mice driven by internal *Myh11* was generated and maintained as we described previously[6]. *Cpt1a*$^{fl/fl}$ mice were crossbred with *Apoe*$^{-/-}$ mice to generate *Cpt1a*$^{fl/fl}$/*Apoe*$^{-/-}$ mice. *Cpt1a*$^{fl/fl}$/*Apoe*$^{-/-}$ mice was then crossbred with 2 independent *Myh11*-CreER$^{T2}$ lines to generate the Y chromosome dependent *Myh11*-CreER$^{T2}$ *Cpt1a*$^{fl/fl}$/ *Apoe*$^{-/-}$ male mice (*Cpt1a*$^{fl/fl}$/*Apoe*$^{-/-}$ mice as control) and the Y chromosome-independent *Myh11*-CreER$^{T2}$/*Cpt1a*$^{fl/fl}$/*Apoe*$^{-/-}$ mice in both male and female (littermates *Myh11*-CreER$^{T2}$ negative/*Cpt1a*$^{fl/fl}$/*Apoe*$^{-/-}$ as control). Tamoxifen (Sigma, T5648, 75 mg/kg/day) was dissolved in corn oil and dosed via oral gavage for 5 consecutive days to induce Cre-mediated recombination. Mice were allowed 9 days to clear the excess tamoxifen. hAPOC3 transgenic (Tg) heterozygous mice were bred with C57BL/6J mice to generate hAPOC3 heterozygous and littermate wild-type control mice. For studies using *Apoe*$^{-/-}$ mice or C57BL/6J wide type mice, animals were purchased from the Jackson Laboratory and acclimatized for at least 1 week at the University of Michigan before any procedures were initiated. All animal procedures were conducted in accordance with protocols approved by the University of Michigan Institutional Animal Care & Use Committee.

#### Animal model

Angiotensin II (AngII) was infused subcutaneously via a mini-pump (Alzet, model 2004 or model 2002) as described earlier[7] to induce AAA. Tail-cuff-based systolic blood pressure measurements were applied before tissue harvesting to ensure successful AngII induction. AAA is defined as a ≥ 50% increase in abdominal aortic diameter. A threshold of 1.2 mm in the suprarenal abdominal aorta was used to define AAA. In the AngII-induced model, some mice died from thoracic aortic rupture[8], which mostly happened in the first 10 days of AngII infusion. These mice were included in the survival analysis but were counted as AAA cases only if they had developed concurrent AAA.

Streptozotocin (STZ) was used to induce hyperglycemia as previously decribed[9]. In brief, 50 mM citrate buffer (pH = 4.5) was used as vehicle to dissolve STZ. 9 weeks

$Apoe^{-/-}$ male mice were injected intraperitoneally with STZ at 60 mg/kg or vehicle for 5 consecutive days. Then, mice were fed with high fat diet (TD.88137, Envigo, HFD). 9 days after the beginning of STZ injection, fasting glucose was measured to unsure success induction of hyperglycemia. AngII (750 ng/kg/min) was then infused to induce AAA. To investigate early transcriptomic alterations, mice were euthanized 8 days after the initiation of AngII infusion, and suprarenal abdominal aortas (SAAs) were collected for bulk RNA sequencing. Due to limited tissue availability, aortas from one and a half mice in the saline-infused groups were pooled to generate one RNA sample, whereas each RNA sample from the AngII-infused groups was derived from an individual mouse. Before tissue collection, mice were fasted overnight, and fasting blood glucose levels were measured on the day of harvest.

To investigate the effect of high fatty acid on AAA, 14-18-week-old h*APOC3* Tg (heterozygous) mice and littermate controls were fed on a standard rodent laboratory diet and infused subcutaneously with AngII (1,000 ng/kg/min) or saline for 2 weeks to induce AAA as we previously decribed[1]. SAAs were collected for bulk tissue RNA sequencing.

For investigating the effect of palmitoyl-carnitine exposure on AAA formation, 10-11-week-old C57BL/6J mice fed a normal rodent laboratory diet were intraperitoneally administered either palmitoyl-L-carnitine (BenchChem, dissolved in saline, 5 mg/kg) or saline daily for 4 weeks. AngII (1,000 ng/kg/min) was infused concurrently throughout the 4-week treatment period.

To investigate the effect of VSMC-specific *Cpt1a* knock out (KO) at early time point, 8-9-week-old male *Myh11*-$CreER^{T2}$/$Cpt1a^{fl/fl}$/$Apoe^{-/-}$ mice ($Cpt1a^{SMKO}$/$Apoe^{-/-}$, internal *Myh11* driven Cre) and the littermates control mice ($Cpt1a^{fl/fl}$/$Apoe^{-/-}$) was dosed with Tamoxifen via oral gavage for 5 consecutive days. After another 9 days, mouse was fed with HFD. After 1 week of HFD feeding, AngII (750 ng/kg/min) was infused subcutaneously via mini-pump for 10 days to induce AAA. Then, the suprarenal abdominal aorta was collected for single-cell RNA sequencing analysis.

To investigate the effect of VSMC-specific *Cpt1a* knock out (KO) on AAA formation, 8-9-week-old male and female *Myh11*-$CreER^{T2}$/$Cpt1a^{fl/fl}$/$Apoe^{-/-}$ mice ($Cpt1a^{SMKO}$/$Apoe^{-/-}$, internal *Myh11* driven Cre) and the littermate control mice ($Cpt1a^{fl/fl}$/$Apoe^{-/-}$) were dosed with Tamoxifen via oral gavage for 5 consecutive days. After another 9 days, mice were fed with HFD. After 1 week of HFD feeding, AngII (1000 ng/kg/min) was infused subcutaneously via mini-pump for 4 weeks to induce AAA. We also used the Y-chromosome based Cre to confirm the finding; the *Myh11*-$CreER^{T2}$/$Cpt1a^{fl/fl}$/$Apoe^{-/-}$ male mice and $Cpt1a^{fl/fl}$/$Apoe^{-/-}$ male controls underwent the same experimental procedures as described above.

Unless specified, no fasting procedures were conducted prior to sample collection. Mice were euthanized with $CO_2$ and infused with 8-10 ml of sterile saline. Perivascular adipose tissue was removed carefully. The suprarenal abdominal aorta was measured and collected promptly. The maximum abdominal aortic diameter was measured using a digital caliper by at least two individuals who were blinded to the experimental groups, and the mean value was used as the result. For bulk-RNAseq, the isolated tissues were snap-frozen in liquid nitrogen and stored at -80°C.

#### Measurement of plasma lipid

At the time of tissue harvesting, whole blood was collected into EDTA-containing anticoagulant blood collection tubes. The blood was then centrifuged at 4°C at 1,500 g for 20 minutes, and the supernatant plasma was collected and stored at -80°C. Plasma total cholesterol (TC) and triglyceride (TG) were measured using enzymatic kits (FUJIFILM Wako Diagnostics).

#### Histology analysis

During tissue harvesting, the suprarenal abdominal aorta was carefully dissected, fixed in neutral buffered formalin (10% v/v), embedded in paraffin, and sectioned into 5 µm thick slices. The H&E and Verhoeff-van Gieson (VVG) staining were performed by the University of Michigan ULAM Pathology Core.

#### Immunofluorescence analysis

Paraffin blocks were sectioned to 5 µM. After dewaxing and rehydration, sections were boiled in 1× EDTA antigen retrieval solution at 95°C for 15 minutes, followed by natural cooling. After washing with PBS three times for 5 minutes each, the sections were blocked in PBS containing 5% donkey serum for 1 hour at 37°C and were incubated with primary antibodies (CPT1A, 1:200, Abcam; CD68, 1:200; TAGLN, 1:200) overnight at 4°C. After three times PBS washes, sections were incubated with Alexa Fluor-labeled secondary antibody (1:400; Jackson ImmunoResearch Laboratories) at 37°C for 1 hour. After PBS washes for 3 times, the sections were mounted with ProLongTM Gold mounting medium and imaged under Keyence Bz-x800 microscope.

#### HASMC cultures and treatment

Human aortic smooth muscle cells (HASMCs) were purchased from Lonza (CC-2571, Walkersville, MD) and Sigma (C-2305). HASMCs were cultured in SMC Growth Medium 2 (Promo Cell, Germany) at 37°C with 5% $CO_2$ in a humidified incubator. Cells were passed at a 1:3 ratio, and passages 4 to 7 were used for experiments. Prior to incubation, HASMCs at 70-90% confluence were starved for 24 hours. The present study mainly used Opti-MEM™ Reduced Serum Medium (Thermo Fisher Scientific) for starvation and drug treatment. In some experiments, we used Dulbecco's Modified Eagle Medium (DMEM, A1443001) to make different glucose concentration mediums. Unless specified, low glucose medium was made by supplementing DMEM with 1.7 mM glucose, 23.3 mannitol, 1% fetal bovine serum (FBS), and 1% Glutamax. High glucose medium was made by supplementing DMEM with 25 mM glucose, 1% fetal bovine serum (FBS), and 1% Glutamax. Palmitic acid (PA) was prepared as we previously described[1]. Briefly, a 50 mM PA stock solution was thawed at 70°C and dissolved in 10% BSA to 5 mM. This solution was then added to Opti-MEM reduced-serum medium to obtain a final concentration of 250 µM. Unless specified, for knock down experiments, HASMCs at 70% confluence were transfected with siRNA at 16 nM in Opti-MEM reduced-serum medium using Lipofectamine RNAiMAX (Thermo Fisher Scientific) according to the manufacturer’s instructions. For overexpression experiments, HASMCs at 70% confluence were transfected with adenovirus at 20 MOI (Multiplicity of Infection) in growth medium overnight, then refreshed with starvation medium for the following treatment.

#### Preparation of adenovirus

Human CPT1A overexpression adenovirus packaging plasmid (pAV[Exp]-CMV>hCPT1A[NM_001876.4]) was purchased from VectorBuilder. The Ad293 cells were transfected with the PacI-linearized plasmid for packaging. After amplification, the recombinant adenoviruses were purified by $CsCl_2$ density gradient ultracentrifugation. Adenovirus titration was performed using the Adeno-X qPCR Titration Kit (Clontech). AdLacZ or AdGFP was used as controls.

#### RNA extraction, RT-qPCR, and bulk RNA sequencing analyses

##### *RNA extraction, reverse transcription, and qPCR*

Total RNA was extracted from mouse tissue or cultured cells using RNeasy Micro kit (74004) or RNeasy Mini kit (74106) (QIAGEN, Hilden, Germany), respectively. cDNA samples were synthesized using oligo(dT) primers and the SuperScript III First-Strand Synthesis System (18080051, Invitrogen). For qRT-PCR analysis, cDNA reverse transcribed from 40 ng RNA was used. Relative mRNA expression was determined using the $2^{-\Delta\Delta Ct}$ method, with *Ppia* being the internal control. Primer sequences used are listed in **Supplementary Table 12**.

##### *RNA sequencing and quantification*

About 1 µg of RNA extracted from cultured HASMCs was submitted to the Advanced Genomics Core at the University of Michigan for RNA-seq analysis. For mouse aortic tissue, about 500 ng RNA samples extracted from the suprarenal abdominal were used. cDNA libraries were prepared using the Illumina NEBNext Ultra RNA Library Prep Kit, and sequencing was conducted on the NovaX 10B 300 cycle to generate 150-base pair paired-end reads. Cutadapt (v2.3) was employed to remove potential low-quality sequences and adapter remnants. The quality of the trimmed data was assessed using FastQC (v0.11.8), and Fastq Screen (v0.13.0) was utilized to screen for various types of contamination. For alignment, reads were mapped to the human reference genome GRCh38 or mouse reference genome GRCm38 (ENSEMBL), using STAR v2.7.8a (Dobin et al., 2013) and count estimates were assigned to genes with RSEM v1.3.3 (Li and Dewey, 2011), which provides count values and Transcripts Per Million (TPM) values.

RNA extraction from AAA tissues of patients with and without diabetes (n = 4/group, age- and sex-matched) was performed by the CHIP team at the University of Michigan. Quality control of raw sequence data was performed using FastQC. We mapped the reads to the hg38 version of the human reference genome (GRCh38, ENSEMBL) using the STAR Aligner (2.7.10a). Gene-level expression was quantified by calculating the read counts for each gene using RNA-SeQC 2 (2.4.2) based on GENECODE v26 gene annotations.

##### *Bulk RNA-seq bioinformatic analysis*

Differentially expressed gene analysis was conducted using the R DESeq2 package[10] (v1.40.1). Unless specified, differentially expressed genes were defined as |log2foldchange| > 1 and a False Discovery Rate (FDR) < 0.05. Gene Ontology Biological process enrichment analysis was performed using clusterProfiler package[11] (v4.8.1). Reactome pathway gene sets were obtained from R msigdbr package (26.1.1) from the Molecular Signatures Database (MSigDB)[12]. Biological process annotations for Reactome pathway gene sets using over-representation analysis were conducted using the enricher function from the R clusterProfiler package[11] (v4.8.1). Gene Set Enrichment Analysis (GSEA) was conducted using the GSEA function from the R clusterProfiler package[11] utilizing the ranking list of all genes sorted by Wald statistic “stat” value from DESeq2, which is calculated by taking the estimated log2foldchange and dividing it by its standard error.

#### **Protein extraction and Western blotting**

Total protein from tissues or cells was extracted using RIPA lysis buffer, separated by SDS-PAGE, and transferred onto nitrocellulose membranes. Membranes were blocked by 5% (w/v) nonfat milk in Tris-buffered saline containing Tween-20 (TBST) at room temperature for 40 minutes and then incubated with primary antibodies at 4°C overnight at room temperature for 2 hours. After three washes with TBST, membranes were incubated with secondary antibodies (Li-Cor Biosciences, Lincoln, NE) at a 1:10,000 dilution for 30 minutes at room temperature. Membranes were washed three additional times with TBST and scanned using the Odyssey Imaging System (Li-Cor Biosciences, Lincoln, NE). Band intensities were quantified using the LI-COR Image Studio Software.

#### Metabolomics

Metabolomics were performed at the University of Michigan Medical School BRCF Metabolomics Core Facility.

##### *Human tissue preparation*

Powdered human aortic tissue samples were carefully weighed (15 ± 5 mg) and transferred to a microtube, and extraction solvent (1:1:1:1 methanol:acetonitrile:water:acetone containing isotope-labeled internal standards) was added in a ratio of 50 µL/mg. Tissue disruption was performed in a Precellys Evolution Touch homogenizer set to 0°C, 6200 rpm, for 3 cycles (20 sec shake time and 30 sec rest time per cycle) After removal from the homogenizer, samples were incubated on ice for 10 minutes and vortexed to remix, then finally centrifuged at 14,000 rmp for 10 min at 4°C. 200 µL of extract was transferred to an autovial for each chromatography method, and dried under a continuous stream of nitrogen at room temperature for 2 hours. Dried samples were reconstituted in 100 µL of 80:20 water/methanol for Ion Paring and Reversed-Phase Chromatography, and in 80/20 Acetonitrile/water for HILIC. A pooled sample for quality control was created by combining 20 µL of extract from each sample and processed as the other samples, for each chromatography method. The pool was run periodically throughout the mass spectrometry analysis.

##### *Cultured cell preparation*

Cells were plated in 10 cm culture dish. After treatment, cells were washed with ice chilled DPBS and then washed with 150 mM ammonium acetate (Sigma Aldrich A7330-100g) which was removed quickly (<30 sec.). The cells were then snap-frozen in liquid nitrogen and stored at -80 °C. For metabolomic extraction, cell plates were removed from -80 °C storage and maintained on dry ice. Working one sample at a time, the cell plate was transferred to a bed of wet ice, and 500 µL of 1:1:1:1 Methanol:Acetone:Acetonitrile:Water containing isotopically labeled internal standards was added. Cells were scraped into a corner of the cell plate and transferred to a microtube. A second 500 µL aliquot of extraction solvent was added to the cell plate to complete the quantitative transfer of the cells. Samples were allowed to rest on wet ice for 10 min, and then centrifuged at 4° C, 14,000 rmp for 10 mins. 400 µL of supernatant was transferred to an autosampler vial and brought to complete dryness using a nitrogen drier in ambient conditions. Samples were reconstituted with 100 µL of water: methanol (8:2 by volume). A pooled sample made from a small amount of extract from each sample was prepared and analyzed alongside the samples for drift correction and quality control purposes.

##### *LC-MS analysis*

Metabolites were analyzed using reversed-phase and ion-pairing liquid chromatography[13] coupled to an Agilent 1290 Infinity II LC/6545 quadrupole time-of-flight mass spectrometry (QTOF-MS) system (Agilent Technologies, Santa Clara, CA).

Reversed-phase chromatography was performed using Waters ACQUITY HSS T3 columns (Waters Corporation, Milford, MA). Mobile phases consisted of water (A), methanol (B), and 2.5% formic acid (C). Metabolites were separated using a 10-min gradient of increasing methanol concentration, followed by a high-organic hold. The proportion of mobile phase C decreased from 4% to 1%. Samples were analyzed in both positive and negative ionization modes

Ion-pairing chromatography for central carbon metabolites was performed using an Agilent ZORBAX RRHD Extend C18 column (2.1 × 150 mm, 1.8 μm) with a ZORBAX SB-C8 guard column. Mobile phases consisted of water/methanol (97:3, v/v; A) and methanol (B), both containing 10 mM tributylamine and 15 mM acetic acid. Metabolites were separated using a 30-min chromatographic method, with acetonitrile back-flushing between injections for column cleaning.

##### *Metabolomic data processing and normalization*

For tissue metabolomics, known metabolites were identified by matching retention times (±0.1 min), accurate masses (±10 ppm), and isotopic profiles to authentic standards and semi-quantified by manual peak integration using Agilent Profinder (v8.00). Metabolite abundance data were normalized using the Systematic Error Removal using Random Forest (SERRF) algorithm[14].

For cell metabolomics, data was processed using a hybrid targeted and untargeted approach. Known metabolites were identified and semi-quantified using Agilent Profinder (v8.00), as described above. Untargeted feature extraction was performed using the Agilent MassHunter Find by Molecular Feature workflow (v7.0), followed by recursive feature extraction using Mass Profiler Pro (v8.0). Metabolite abundance was normalized to cellular protein content determined using a Pierce BCA protein assay (Thermo Fisher Scientific). Targeted metabolites and untargeted features were combined, and signal drift was corrected using the SERRF algorithm. Redundant features, including isotopes, adducts, and in-source fragments, were removed using Binner[15]. Metabolite annotations were assigned using the RefMet database or an in-house library of authentic standards, corresponding to Metabolomics Standards Initiative (MSI) level III and level I identifications, respectively.

##### *Data analysis.*

In the experiment of CPT1A overexpression followed by low glucose or high glucose treatment, the experiment was analyzed in a 2x2 factorial design. Briefly, peak intensity tables from three ionization modes (reversed-phase positive, reversed-phase negative, and ion-pairing negative) were divided by total protein per sample. Differential analysis followed the MetaboAnalyst 6.0 statistical framework[16]. Zeros and missing values (below limit of quantification) were imputed with the minimum detected intensity of the dataset (ReplaceMin). Intensities were then log2-transformed, mean-centered, and Pareto-scaled per feature. Two-way ANOVA (intensity ~ overexpression × glucose level) was performed. Fold changes were calculated as ratios of group means on pre-normalization data. Benjamini-Hochberg FDR correction was applied.

#### [U-$^{13}C$]-Glucose Flux Assays

HASMCs were seeded in 10 cm culture dish and allowed to grow to 70% confluence. The cells were then transfected with AdGFP or AdCPT1A at 20MOI in culture medium. After 20 h, the medium was refreshed and cells were starved in DMEM+1.7mM glucose +1% FBS+1% Glutamax for another 24 h. Then, the cells were treated with 10mM [U-$^{13}C$]-Glucose in DMEM supplemented with 1% Glutamax for 2 hours. Cells were rapidly washed with ice-cold DPBS and 150 mM ammonium acetate (Sigma Aldrich A7330). The samples were snap-frozen by pouring liquid nitrogen on the plate, and intracellular metabolites were extracted as described above, except that the extraction solvent did not contain isotopically labeled internal standards. Metabolites were analyzed at the University of Michigan Medical School BRCF Metabolomics Core Facility using ion-pairing LC-MS as described above. Isotopologues were identified by matching retention times and accurate masses (±10 ppm) to authentic standards using the isotopologue extraction workflow in Agilent Profinder (v8.0), with automatic correction for natural isotope abundance. Isotopologue distributions were analyzed to assess glucose-derived carbon incorporation into intermediates of glycolysis, the tricarboxylic acid (TCA) cycle, and the pentose phosphate pathway (PPP).

#### Glucose uptake assay

Glucose uptake was measured using the Glucose Uptake-Glo™ Assay Kit (Promega, Madison, WI, USA; Cat. No. J1341) according to the manufacturer's instructions. Following the indicated treatments, cells were washed with DPBS to remove residual glucose and incubated with 1 mM 2DG for 10 min at room temperature. Glucose uptake was terminated by adding Stop Buffer. After neutralization, 2-deoxyglucose-6-phosphate (2DG6P) detection reagent was added, and the samples were incubated for 1 h at room temperature. Luminescence was measured using the GloMax® instrument. Background well was incubated with DPBS without 2DG.

#### Palmitic acid uptake assay

For PA uptake assay, HASMCs were washed twice with serum- glucose-free DMEM and incubated in serum-glucose free DMEM for 2-3 h at 37°C. Cells were then washed 3 times with Krebs-Ringer-HEPES (KRH) buffer. After that, cells were incubated with serum- glucose-free KRH or serum-free KRH with glucose concentration at 10 mM before the following treatment. At the start of the incubation, the [1-14C] palmitate/BSA complex was added so that the final concentration of palmitate amounted to 100 µM. After 5 min, the medium was removed immediately by aspiration. Cells were washed 3 times in ice-cold PBS to wash away unincorporated radiolabeled [1-14C] palmitate and solubilized with 500 ul of 1N NaOH. 40 ul aliquot of the lysed cells was used to measure protein content using BCA protein assay kit. [14C] levels (400 ul) were measured by liquid scintillation counting and normalized to protein concentration.

#### Intracellular lactate measurement

Intracellular lactate levels were measured using the L-Lactate Assay Kit (Abcam, ab65330). Briefly, cells were washed with cold DPBS and lysed directly in culture plates using Assay Buffer 2. The cells were scraped into a 1.5 mL tube, vortexed briefly, and kept on ice for 5 min. After centrifugation in maximal speed at 4°C, supernatants were collected and protein concentration was measured. The remaining supernatants were deproteinized by adding 0.09 volumes of 70% perchloric acid to achieve a final concentration of 1 M. After centrifugation to remove precipitated proteins, the supernatants were neutralized with potassium hydroxide, and the pH was confirmed to be between 6.5 and 8.0. Samples and lactate standards were then mixed with the reaction mixture in a 96-well plate and incubated at 37°C for 1 h in the dark. Absorbance was measured at 570 nm, and lactate concentrations were calculated from the standard curve. Protein quantification was used for normalization.

#### Seahorse assay

Agilent Seahorse XFe96 Analyzer (Agilent Technologies) was used to measure the metabolic function in living cells. Seahorse XF DMEM (Cat No 103575-100) supplemented with 1 mM pyruvate, 2 mM glutamine, and 10 mM glucose was used as assay medium. In brief, cells were cultured in the Agilent 96-well culture plates. After treatment, glycolytic assay, mitochondrial stress assay, and pyruvate oxidation assay were performed. Real-time extracellular acidification rate (ECAR) and oxygen consumption rate (OCR) were measured. After the assay, cells were lysed using 0.1 M NaOH, and total protein was used for normalization.

For the glycolytic assay, after washing, cells were incubated at 37°C in a non-$CO_2$ incubator for 60 minutes prior to the assay. Before starting the XF assay, the cells were refreshed with warm assay medium. The sequential administration of drugs occurred as follows: A) 0.5 µM rotenone +0.5 µM antimycin A; B) 50 mM 2DG.

For the mitochondrial stress assay, after washing, cells were incubated at 37°C in a non-$CO_2$ incubator for 60 minutes prior to the assay. The sequential administration of drugs occurred as follows: A)1 µM oligomycin; B) 1 µM FCCP; and C) 0.5 µM rotenone +0.5 µM antimycin A.

For the pyruvate stress assay, after washing, cells were incubated at 37°C in a non-$CO_2$ incubator for 60 minutes prior to the assay. The sequential administration of drugs occurred as follows: A) 2 µM UK5099; B)1 µM oligomycin; C) 1 µM FCCP; and D) 0.5 µM rotenone +0.5 µM antimycin A.

#### Mitochondrial membrane potential measurement

Cells were cultured in a 96-well plate with a clear bottom and black edges and treated accordingly. After washing with HBSS, cells were incubated with 10 µM JC-10 dye (22204, AAT Bquest) in serum-free DMEM without phenol red (11054, Thermo Fisher Scientific) for 30 minutes at 37°C. Fluorescence values were then recorded in a microplate reader at specific excitation/emission wavelengths. The mitochondrial membrane potential was calculated as $\Delta\psi$ = (580/560-blank) / (520/510-blank).

#### Mitochondrial ROS measurement

Cells were cultured in a 96-well plate with a clear bottom and black edges and treated accordingly. After washing, cells were incubated with 1× mtROS dye (1000991, Stem Cell, Canada) in HHBS for 30 minutes at 37°C. Fluorescence values were measured at excitation wavelength (Ex) 580 nm and emission wavelength (Em) 560 nm in a fluorescence microplate reader. Background signals from cell-free blank wells were subtracted.

#### CHIP-qPCR

Chromatin immunoprecipitation (ChIP) was conducted using a ChIP Assay Kit (Cell Signaling Technology, 9003) according to the manufacturer’s instructions. Briefly, HASMCs were fixed with 1% paraformaldehyde, followed by glycine quenching and cell lysis. Chromatin was fragmented by micrococcal nuclease digestion and subsequent sonication. The fragmented chromatin was incubated with antibodies against H3K9ac (rabbit, 1:50), H4K5ac (rabbit, 1:50), or control IgG (1 µg), followed by immunoprecipitation using Protein G magnetic beads. After a series of washes, the immunoprecipitated chromatin was eluted, and crosslinks were reversed by incubation at 65°C. DNA was subsequently purified and subjected to quantitative PCR (qPCR) analysis. Primer sequences are provided in **Supplementary Table 12**.

#### Single cell preparation

Single cell isolation was performed as previously did[17]. At the day of tissue harvesting, an enzyme cocktail was prepared in advance as follows: 3 mg/ml collagenase type II (equal to 900 U/ml, LS004176, Worthington Biochemical), 0.15 mg/ml collagenase type XI (C7657, Sigma), 1 U/ml elastase lyophilized (LS002292, Worthington), 0.24 mg/ml hyaluronidase type I (H3506, Sigma), and 2.38 mg/ml 4-(2-hydroxyethyl)-1-piperazineethanesulfonic acid (HEPES, H4034, Sigma) in HBSS (with $Ca^{2+}$ and $Mg^{2+}$).

For each group, the suprarenal abdominal aortas of 4 mice without dissection were pooled in ice-cold Hanks’ balanced salt solution (HBSS, without $Ca^{2+}$ and $Mg^{2+}$) with 10% FBS. Aortas were cut into small pieces by scissors and then moved into enzyme cocktail. Tissues were digested in a 37°C water bath for 1 hour. 10% FBS HBSS without $Ca^{2+}/Mg^{2+}$ was then added to stop the digestion, and cell suspensions were filtered through a 40-µm cell strainer, centrifuged at 350 g for 5 minutes, and resuspended in 5% FBS HBSS without $Ca^{2+}/Mg^{2+}$. About 100,000 cells from each group were then sent to the University of Michigan Genomic Core for cell viability analysis and single cell RNA sequencing. In this study, the cells had viability >80% in both groups.

#### Single cell RNA-seq and bioinformatic analysis

The single cell RNA-seq was performed at the University of Michigan Genomic Core using the 10x Genomics 3′ single-cell standard workflow. The library was sequenced using Illumina NovaSeq X Series 10B Reagent Kit (100 Cycle). Raw single-cell RNA sequencing data were processed using Cell Ranger (version 10.0.0; 10x Genomics). Sequencing reads were aligned to the mouse reference genome (GRCm39; 10x Genomics reference package refdata-gex-GRCm39-2024-A), and gene expression matrices were generated using the Cellranger count pipeline.

##### *Single-cell RNA-seq preprocessing*

Raw 10x Genomics feature-barcode matrices were loaded to R software with Read10X() function in Seurat package[18]. Genes detected in fewer than 5 cells and cells with fewer than 200 detected genes were discarded (min.cells = 5, min.features = 200). Mitochondrial transcript percentage was computed per cell from Mt-gene regular expressions. Data from control and VSMC-specific *Cpt1a* knockout (KO) mice were merged for downstream analysis. High-quality cells expressing 500-7,500 genes with less than 10% mitochondrial transcript content were retained. Gene expression data were normalized using the NormalizeData function, and the 2,000 most variable genes were identified using FindVariableFeatures with the variance-stabilizing transformation method.

##### *Dimensionality reduction, clustering, and cell-type annotation*

Expression values were scaled using ScaleData. Principal-component analysis was computed based on the variable features. The first 30 principal components were used for neighbor detection, unsupervised clustering (resolution = 0.3), and uniform manifold approximation and projection (UMAP) visualization. The DotPlot function was used to examine the expression of cell-type-specific genes within each cell cluster for cell classification. We used the following cell-type-specific genes as we did before[19]: Smooth Muscle Cells (*Myh11, Acta2, Tagln*), Fibroblasts (*Dcn, Col1a1, Col3a1*), Endothelial Cells (*Cdh5, Pecam1, Fabp4*), Macrophages (*Cd68, Trem2, Lyz2), Neutrophlis (S100a8*, *S100a9*, Il1b*),* Dendritic Cells (*Cst3, Irf8*), T Cells (*Cd3d, Cd3g, Cd28*), B Cells (Ly6d*, Cd79a, Cd79b*). For clusters that did not exhibit clear enrichment of these canonical markers, cluster-specific genes identified using the FindAllMarkers function were manually examined (**Supplementary Table 13**), leading to the additional identification of Schwann cells and proliferating cells.

##### *VSMC subclusters characterization and functional module analysis*

VSMC clusters were extracted for further analysis using the subset function. Cluster-specific marker genes were identified using FindAllMarkers (min.pct = 0.25, thresh.use = 0.25), and representative markers were visualized using DoHeatmap. To characterize the functional heterogeneity of VSMCs, we manually curated gene signatures representing nine biological processes and calculated module scores for individual cells using the Seurat AddModuleScore function. The gene sets included: Contractile phenotype (*Acta2*, *Actg2*, *Cnn1*, *Lmod1*, *Myh11*, *Myl9*, *Myocd*, *Smtn*, *Tagln*, *Tpm1*, *Tpm2*), synthetic/ECM remodeling phenotype (*Bgn*, *Col14a1*, *Col1a1*, *Col1a2*, *Col3a1*, *Col5a1*, *Col5a2*, *Col8a1*, *Dcn*, *Fn1*, *Klf4*, *Lgals3*, *Mmp14*, *Mmp2*, *Postn*, *Serpine1*, *Spp1*, *Timp1*), inflammation (*Csf1, Cxcl12, Nfkb1, Nfkbia, Relb, Vcam1*), fatty-acid oxidation (*Acaa2*, *Acadl*, *Acadm*, *Acads*, *Acadvl*, *Cpt2*, *Echs1*, *Eci1*, *Eci2*, *Etfa*, *Etfb*, *Etfdh*, *Hadh*, *Hadha*, *Hadhb*, *Slc25a20*), lipid/oxidative stress (*Acsl4*, *Atf3*, *Ddit3*, *Ddit4*, *Ftl1*, *Gclc*, *Gclm*, *Hmox1*, *Nfe2l2*, *Nqo1*, *Ptgs2*, *Slc7a11*, *Sod2*, *Txnrd1*), OXPHOS (*Atp5pb*, *Cox4i1*, *Cox5a*, *Cox5b*, *Cox6a1*, *Cox6b1*, *Cox6c*, *Cox7a2*, *Cox8a*, *Cyc1*, *Ndufa10*, *Ndufa13*, *Ndufa9*, *Ndufb5*, *Ndufb8*, *Ndufs1*, *Ndufs2*, *Ndufs3*, *Ndufs4*, *Ndufs7*, *Ndufs8*, *Ndufv1*, *Ndufv2*, *Ndufv3*, *Sdha*, *Sdhb*, *Sdhc*, *Sdhd*, *Uqcr10*, *Uqcr11*, *Uqcrb*, *Uqcrc1*, *Uqcrc2*, *Uqcrfs1*, *Uqcrh*), TCA cycle (*Aco2*, *Cs*, *Dlst*, *Fh1*, *Idh2*, *Idh3a*, *Idh3b*, *Idh3g*, *Mdh2*, *Ogdh*, *Sdha*, *Sdhb*, *Sdhc*, *Sdhd*, *Sucla2*, *Suclg1*, *Suclg2*), aerobic glycolysis (*Aldoa*, *Eno1*, *Gapdh*, *Hk1*, *Hk2*, *Ldha*, *Ldhb*, *Pfkfb3*, *Pfkl*, *Pfkm*, *Pfkp*, *Pgam1*, *Pgk1*, *Pgm1*, *Pgm2*, *Pkm*, *Slc16a1*, *Slc16a3*, *Slc2a1*), and mitochondrial pyruvate utilization (*Dlad*, *Mpc1*, *Mpc2*, *Pdha1*, *Pdhb*, *Pdp1*, *Pdp2*). Module scores were standardized to z-scores and averaged within each VSMC cluster for heatmap visualization.

##### *Differential gene expression and pathway enrichment analysis*

Differential gene expression between *Cpt1a* KO and control VSMCs was assessed using FindAllMarkers (min.pct = 0.25, thresh.use = 0.25). Genes with p_val_adj < 0.05 0.05 were considered statistically significant. Gene Ontology (GO) enrichment analysis was performed using the clusterProfiler package[11] and the mouse annotation database org.Mm.eg.db.

#### **Acetyl-CoA measurement using genetically encoded fluorescent biosensor**

We applied a genetically encoded fluorescent biosensor (PancACe)[20] to measure subcellular acetyl-CoA. The lentiviral expression vectors of cytoplasmic PancACe (215708), Nuclear PancACe (215706), Mitochondrial PancACe (215710), Cytoplasmic cpGFP (215709), Nuclear cpGFP (215707), and Mitochondrial cpGFP (215711) were gifts from Katharine Diehl and were obtained from AddGene. For each construct, a 10-cm dish of HEK293T at 80% confluency in standard DMEM with 10% FBS was transfected with 9.8 µg provirus plasmid, 8.8 µg HIV gag-pol plasmid (psPAX2), and 2.8 µg VSV-G plasmid (pMD2.G) using 43 ul P3000 and 43 ul Lipofectamine 3000 in 2 mL OptiMEM. After 20-24 h, the cells were refreshed with 10 mL DMEM with 2% FBS. After another 36 h, the supernatant was collected at stored at 4°C whereas the cells were refreshed with 10 mL DMEM with 2% FBS for an additional 24 h. Then, the supernatant was collected and combined with the stored medium collected at 36 h. The virus-containing supernatant was centrifuged at 3000 rpm for 5min at 4°C, then filtered through a 0.45 µM filter. 3 mL of 20% sucrose was added to the bottom of the tube, and the virus was then centrifuged using SureSpin 630 rotor at 26000 rpm, 4°C, for 2 hours. After removing the supernatant, the pellets were dissolved in 150 ul DMEM with 10% FBS overnight at 4°C. Then, the virus was aliquoted and stored at -80°C.

HASMCs were plated in a 96-well plate with a clear bottom and black edges (Corning, 3904). When they reached 60% confluence, the HASMCs were transfected with one of six lentiviral biosensor constructs using 0.05 µL aliquots of viral stock in 50 µl culture medium for 24 h. Cells were subsequently transduced with AdLacZ or AdCPT1A at 20MOI in 50 µL of culture medium for an additional 18-22 h. The medium was then replaced with fresh culture medium, and cells were maintained for another 32 h before imaging. Live-cell fluorescence imaging was performed using a Nikon W1-SoRa confocal microscope equipped with a 20× dry objective. Cells were maintained at 37°C and 5% $CO_2$ using a stage-top incubator throughout imaging. Excitation was performed at 405 and 488 nm, and emission was measured at 515 nm. Excitation at 488 nm produced an acetyl-CoA-responsive GFP fluorescence signal upon acetyl-CoA binding to the bacterial acetyl-CoA-binding protein, whereas excitation at 405 nm generated a relatively acetyl-CoA-insensitive reference signal for normalization of biosensor expression. For each independent experiment, laser power and detector gain were determined based on the brightest cells during an initial survey of the different reporter conditions and were kept consistent throughout the experiment. For each well, 9-16 fields of view (FOVs) were acquired.

Fluorescence images were processed using Fiji as previously described[20]. Briefly, images from both channels were subjected to rolling-ball background subtraction (radius = 50 pixels) and Gaussian smoothing ($\sigma$ = 2 pixels). We then used the image calculator tool to create two new images. Ratiometric fluorescence images were generated by dividing the background-corrected 488-nm channel by the corresponding 405-nm reference channel. To define regions of interest, the two processed fluorescence channels were summed, and an intensity-based mask was generated using Otsu's automatic thresholding method. The resulting regions of interest were applied to the ratiometric images, and the mean 488/405 fluorescence ratio and corresponding measurement area were quantified for each FOV. For each well, the outlier FOV was removed, and the remaining FOVs were used to calculate an area-weighted mean value for the well. For compartment-specific measurements, PancACe and cpGFP control biosensors were expressed in separate wells. The acetyl-CoA-dependent fluorescence signal was calculated by normalizing the PancACe fluorescence ratio to that of the cpGFP control, as $(F488/F405)_{PancAce}/(F488/F405)_{cpGFP.}$

### Supplementary Figures

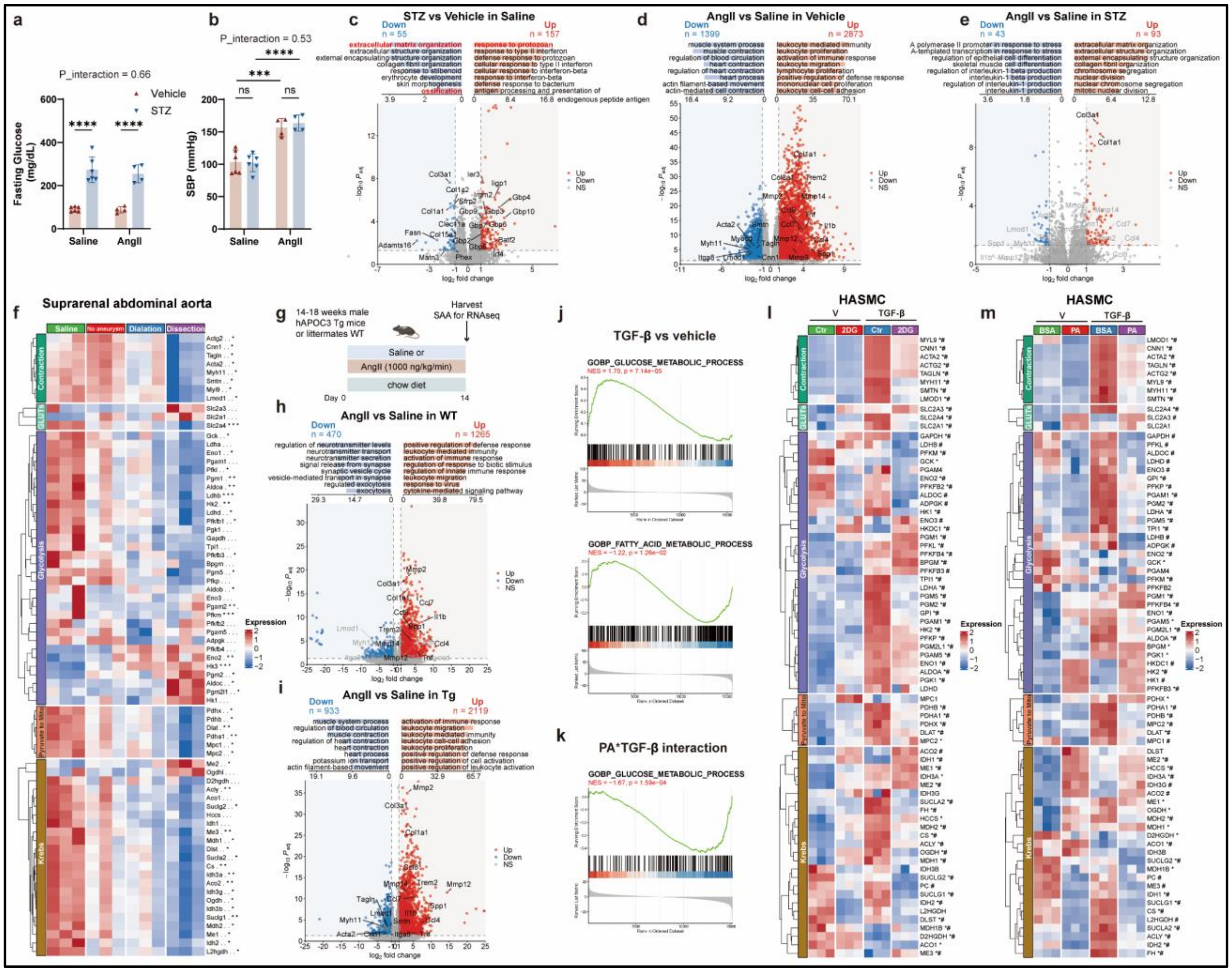


#### Supplementary Figure. 1: Glucose and fatty acid exert opposing effects on VSMC contractile identity (Supplement to Figure 1)

**a**, Fasting blood glucose levels measured before AngII infusion in the streptozotocin (STZ)-induced diabetic abdominal aortic aneurysm (AAA) RNA-seq study. **b**, Systolic blood pressure (SBP) measured before tissue harvest. **c-e**, Volcano plot (bottom) and Gene Ontology biological process enrichment (up) of differentially expressed genes in suprarenal abdominal aortas (SAAs) under the following comparisons: **c,** STZ + Saline vs vehicle + Saline (|Log2 fold change| > 1, P_adj < 0.05); **d,** vehicle + AngII vs vehicle + Saline (|Log2 fold change| > 1, P_adj < 0.05); **e,** STZ + AngII vs STZ + Saline (|Log2 fold change| > 1, P_adj < 0.05). **f,** RNA-seq data of SAAs showing different disease severity from $Ldlr^{-/-}$ mice with high fat diet (HFD) + AngII induced AAA were retrieved from our previously conducted study[21]. Shown are the expression levels of genes involved in VSMC contraction, glucose transport, glycolysis, mitochondrial pyruvate import, and the Krebs cycle. * Indicate differentially expressed genes compared with saline group (|Log2 fold change| > 1, P_adj < 0.05). **g**, Experimental design of the AAA RNA-seq study in human APOC3 transgenic (Tg) mice. 14-18-week-old h*APOC3* Tg mice and littermate control wild-type (WT) mice were infused with saline or AngII (1,000 ng/kg/min) for 14 days. SAAs were then collected for RNA-seq. **h-i**, Volcano plot (bottom) and Gene Ontology biological process enrichment (up) of differentially expressed genes in suprarenal abdominal aortas (SAAs) under the following comparisons: **h,** AngII vs Saline in WT mice (|Log2 fold change| > 1, P_adj < 0.05); **i,** AngII vs Saline in hAPOC3 Tg mice (|Log2 fold change| > 1, P_adj < 0.05). **j-m**, HASMCs were starved in OptiMEM for 24 hours, followed by incubation with TGF-β (10 ng/ml) or vehicle in the presence or absence of 2-deoxy-D-glucose (2DG, 10 mM); or in the presence of palmitic acid (PA, 250 uM) or vehicle, for another 24 hours. Total RNA was extracted for RNA-seq. **j,** Gene set enrichment analysis of “GOBP Glucose metabolic process” or “GOBP Fatty acid metabolic process” pathways. Genes were ranked according to the Wald statistic from DESeq2 for the comparison between TGF-β and vehicle treatments in the absence of 2DG. **k,** Gene set enrichment analysis of “GOBP Glucose metabolic process” pathway. Genes were ranked according to the Wald statistic from DESeq2 for the interaction term between PA and TGF-β treatment. **l-m**, Heatmap showing the expression levels of genes involved in VSMC contraction, glucose transport, glycolysis, mitochondrial pyruvate import, and the Krebs cycle in the indicated groups. * indicates TGF-β affected genes in vehicle conditions; $^{\#}$ indicates 2DG or PA affected genes on TGF-β treated conditions (P_adj < 0.05). Data are presented as dots and Mean ± SEM (**a-b**). Two-way ANOVA followed by Sidak post hoc analysis for **a-b**. ***, P < 0.001; ****, P < 0.0001; ns, non-significant; SBP, systolic blood pressure; STZ, streptozotocin; WT, wild type; Tg, transgenic; 2DG, 2-deoxy-D-glucose.

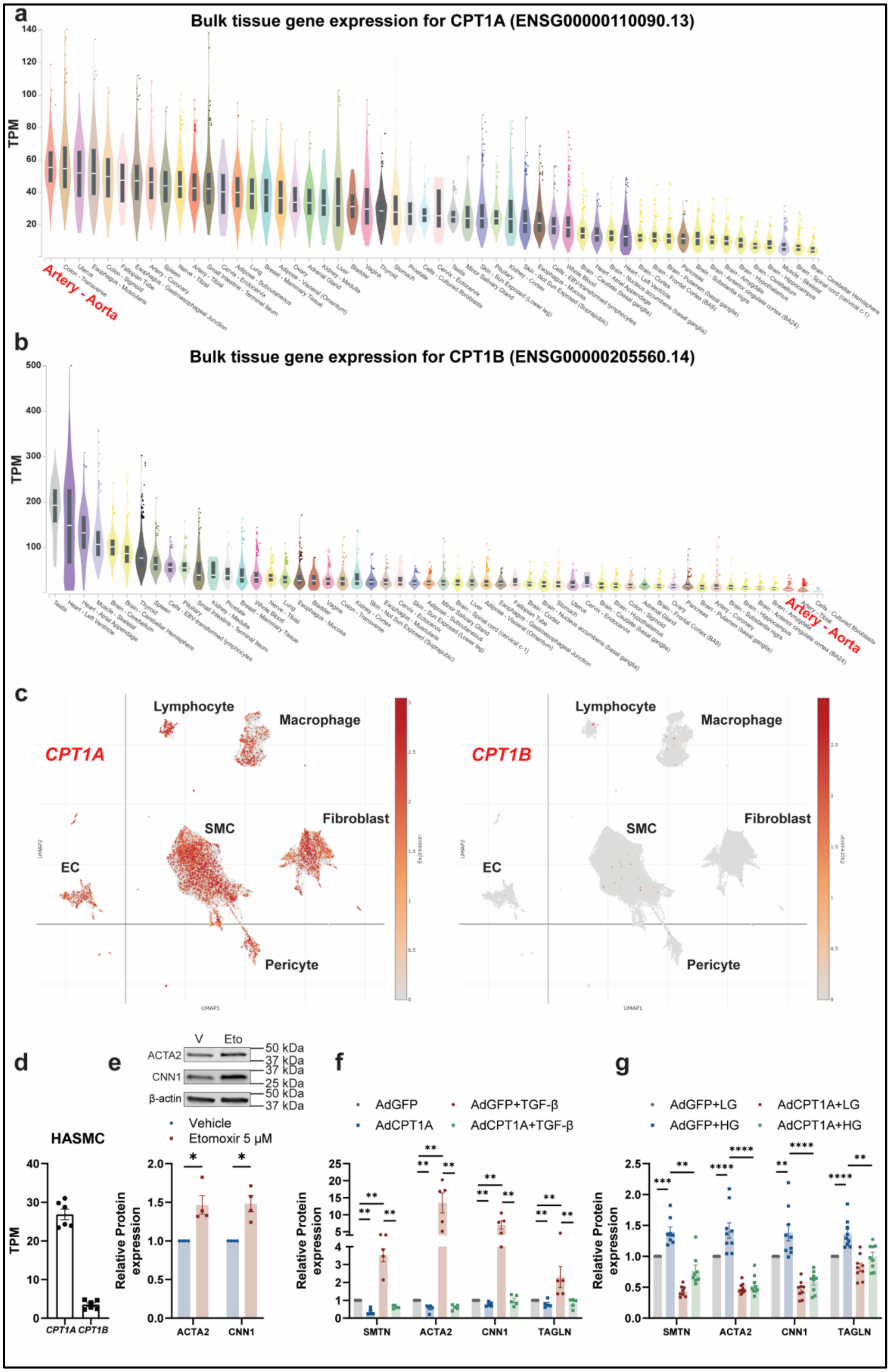


a
Bulk tissue gene expression for CPT1A (ENSG00000110090.13)
TPM
140
120
100
80
60
40
20
Artery - Aorta
Colon - Transverse
Uterus
Esophagus - Muscularis
Colon - Sigmoid
Fallopian Tube
Esophagus - Gastroesophageal Junction
Artery - Coronary
Spleen
Nerve - Tibial
Artery - Tibial
Small Intestine - Terminal Ileum
Cervix - Endocervix
Adipose - Subcutaneous
Lung
Breast - Mammary Tissue
Adipose - Visceral (Omentum)
Ovary
Adrenal Gland
Kidney - Medulla
Liver
Bladder
Vagina
Thyroid
Stomach
Prostate
Cells - Cultured fibroblasts
Cervix - Ectocervix
Testis
Minor Salivary Gland
Skin - Sun Exposed (Lower leg)
Pituitary
Kidney - Cortex
Skin - Not Sun Exposed (Suprapubic)
Esophagus - Mucosa
Cells - EBV-transformed lymphocytes
Whole Blood
Brain - Caudate (basal ganglia)
Heart - Atrial Appendage
Brain - Nucleus accumbens (basal ganglia)
Heart - Left Ventricle
Brain - Cortex
Brain - Frontal Cortex (BA9)
Brain - Putamen (basal ganglia)
Pancreas
Brain - Substantia nigra
Brain - Anterior cingulate cortex (BA24)
Brain - Amygdala
Brain - Hypothalamus
Brain - Cerebellum
Brain - Hippocampus
Muscle - Skeletal
Brain - Spinal cord (cervical c-1)
Brain - Cerebellar Hemisphere
b
Bulk tissue gene expression for CPT1B (ENSG00000205560.14)
TPM
500
400
300
200
100
Testis
Heart - Left Ventricle
Heart - Atrial Appendage
Muscle - Skeletal
Brain - Cerebellum
Brain - Cerebellar Hemisphere
Thyroid
Spleen
Cells - EBV-transformed lymphocytes
Pituitary
Small Intestine - Terminal Ileum
Kidney - Medulla
Prostate
Breast - Mammary Tissue
Whole Blood
Nerve - Tibial
Lung
Esophagus - Mucosa
Bladder
Vagina
Colon - Transverse
Kidney - Cortex
Skin - Not Sun Exposed (Suprapubic)
Esophagus - Muscularis
Cervix - Ectocervix
Skin - Sun Exposed (Lower leg)
Adipose - Subcutaneous
Minor Salivary Gland
Brain - Spinal cord (cervical c-1)
Liver
Adipose - Visceral (Omentum)
Esophagus - Gastroesophageal Junction
Fallopian Tube
Brain - Cortex
Brain - Nucleus accumbens (basal ganglia)
Stomach
Uterus
Cervix - Endocervix
Brain - Caudate (basal ganglia)
Brain - Hypothalamus
Colon - Sigmoid
Adrenal Gland
Brain - Frontal Cortex (BA9)
Ovary
Pancreas
Brain - Putamen (basal ganglia)
Artery - Coronary
Brain - Substantia nigra
Brain - Hippocampus
Brain - Anterior cingulate cortex (BA24)
Brain - Amygdala
Artery - Aorta
Artery - Tibial
Cells - Cultured fibroblasts
c
CPT1A
Lymphocyte
Macrophage
SMC
Fibroblast
EC
Pericyte
UMAP1
UMAP2
Expression
3
2.5
2
1.5
1
0.5
0
CPT1B
Lymphocyte
Macrophage
SMC
Fibroblast
EC
Pericyte
UMAP1
UMAP2
Expression
2.5
2
1.5
1
0.5
0
d
HASMC
TPM
40
30
20
10
0
CPT1A
CPT1B
e
V
Eto
ACTA2
50 kDa
37 kDa
CNN1
37 kDa
25 kDa
β-actin
50 kDa
37 kDa
Vehicle
Etomoxir 5 μM
Relative Protein expression
2.0
1.5
1.0
0.5
0.0
*
*
ACTA2
CNN1
f
AdGFP
AdCPT1A
AdGFP+TGF-β
AdCPT1A+TGF-β
Relative Protein expression
25
20
15
10
5
4
3
2
1
0
** ** **
** ** **
** ** **
** ** **
SMTN
ACTA2
CNN1
TAGLN
g
AdGFP+LG
AdGFP+HG
AdCPT1A+LG
AdCPT1A+HG
Relative Protein expression
2.5
2.0
1.5
1.0
0.5
0.0
*** **
**** ****
** ****
**** **
SMTN
ACTA2
CNN1
TAGLN

#### Supplementary Figure. 2: CPT1A governs metabolic balance and VSMC phenotype (Supplement to Figure 2)

**a-b**, Expression of CPT1A (**a**) and CPT1B (**b**) (transcripts per million) across different tissues from Genotype-Tissue Expression (GTEx) Portal[22]; **c**, Single-cell RNA-seq analysis of human aortic cell populations showing CPT1A (**c**) and CPT1B (**d**) expression (SCP1265) in Single Cell Portal (Broad Institute)[23]. **d**, Expression levels of CPT1A and CPT1B (TPM) in HASMCs under basal conditions (without TGF-β, 2-deoxy-D-glucose, or palmitic acid treatment). RNA-seq data were obtained from the experiments described in Supplementary Figure 1. **e,** Human aortic smooth muscle cells (HASMCs) were starved in OptiMEM for 24 hours and then treated with vehicle (DMSO) or etomoxir (5 μM) for another 24 hours. Total protein was extracted for Western blot (quantification data from 4 independent experiments). **f**, HASMCs were transfected with adenovirus GFP (AdGFP) or CPT1A (AdCPT1A) at 20 MOI for 18-22 hours in a growth medium, which were then refreshed with OptiMEM for another 24 hours. The cells were then treated with TGF-β (10 ng/ml) or vehicle for another 24 hours. Total protein was extracted for Western blot. Quantification analysis from 5 independent experiments. **g**, HASMCs were transfected with AdGFP or AdCPT1A (20 MOI) for 18-22 hours in a growth medium, then refreshed with low glucose medium (LG, 1.7 mM glucose) for another 24 hours. The cells were then refreshed with LG or high glucose (HG, 25 mM glucose) medium for another 24 hours. Total protein was extracted for Western blot. Quantification analysis from 8-9 independent experiments. Data are presented as dots and Mean ± SEM (**e-g**). Mann-Whitney U test for **e-g**. *, $P < 0.05$; **, $P < 0.01$; ***, $P < 0.001$; ****, $P < 0.0001$; Eto, etomoxir; LG, low glucose; HG, high glucose.

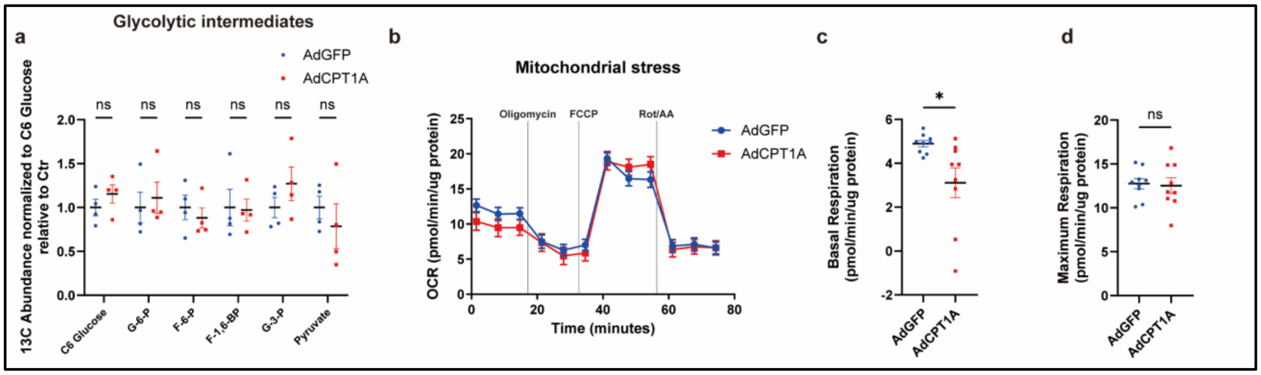


**Supplementary Figure. 3: CPT1A-mediated LCAC accumulation impairs mitochondrial glucose utilization (Supplement to Figure 3).**

**a**, HASMCs were transfected with adenovirus GFP (AdGFP) or CPT1A (AdCPT1A) (20 MOI) for 21 hours in a growth medium, then refreshed with low glucose (LG) medium for another 24 hours. The cells were then refreshed with [U-$^{13}C_6$] glucose tracing medium (10 mM [U-$^{13}C_6$] glucose + 1% GlutaMAX) for another 2 hours. Whole cells were collected for metabolomics. Shown are the abundances of [U-$^{13}C_6$] glucose-derived glycolysis intermediates in the AdGFP and AdCPT1A groups, normalized to [U-$^{13}C_6$] glucose abundance except for [U-$^{13}C_6$] glucose itself. **b-d**, HASMCs were transfected with AdGFP or AdCPT1A (20 MOI) for 24 hours in a growth medium, and then refreshed with OptiMEM for another 24 hours. Seahorse mitochondrial stress assay was performed. **b**, tracing of the oxygen consumption rate (OCR); **c**, basal respiration; **e**, maximal respiration. Data are presented as dots and Mean ± SEM (**a**, **c-d**). Unpaired t-test or Mann-Whitney U test for **a**; Unpaired t-test for **c-d**. *, $P < 0.05$; ns, non-significant; G-6-P, glucose 6-phosphate; F-6-P, fructose 6-phosphate; F-1,6-BP, fructose 1,6-bisphosphate; G-3-P, glyceraldehyde 3-phosphate.

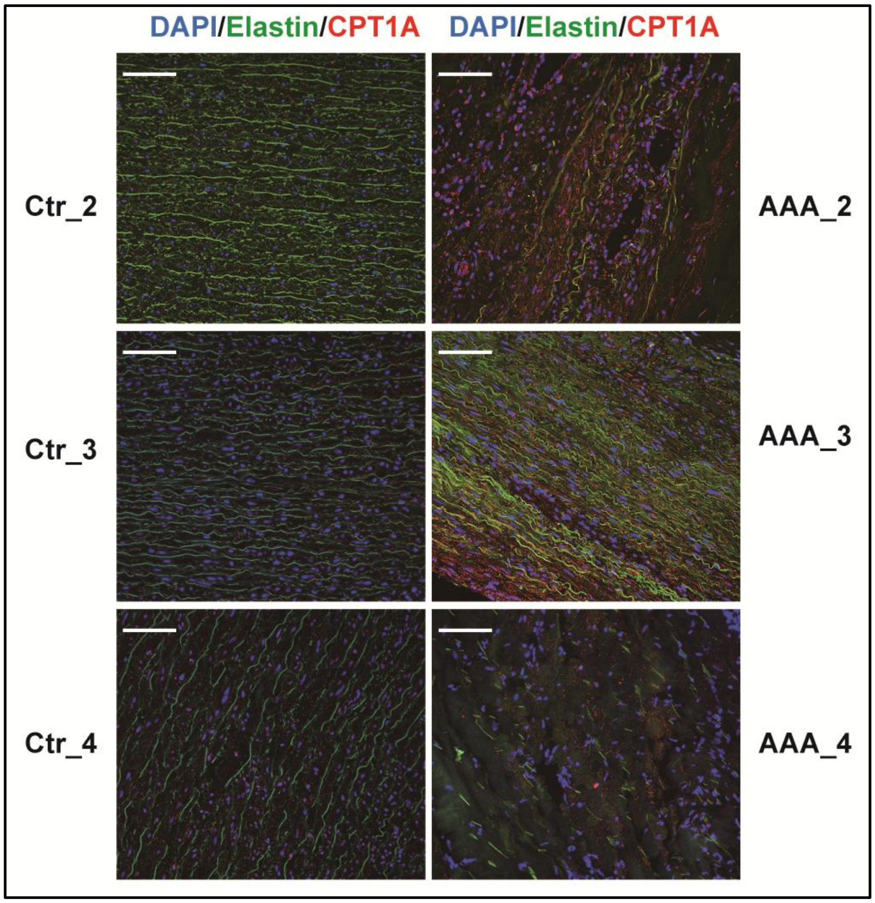


**Supplementary Figure. 4: Increased CPT1A level in human abdominal aortic aneurysm (AAA) tissue**

Additional immunofluorescence images of CPT1A staining in non-aneurysmal control abdominal aortas and AAA tissues from human patients. Scale bars=50 µm.

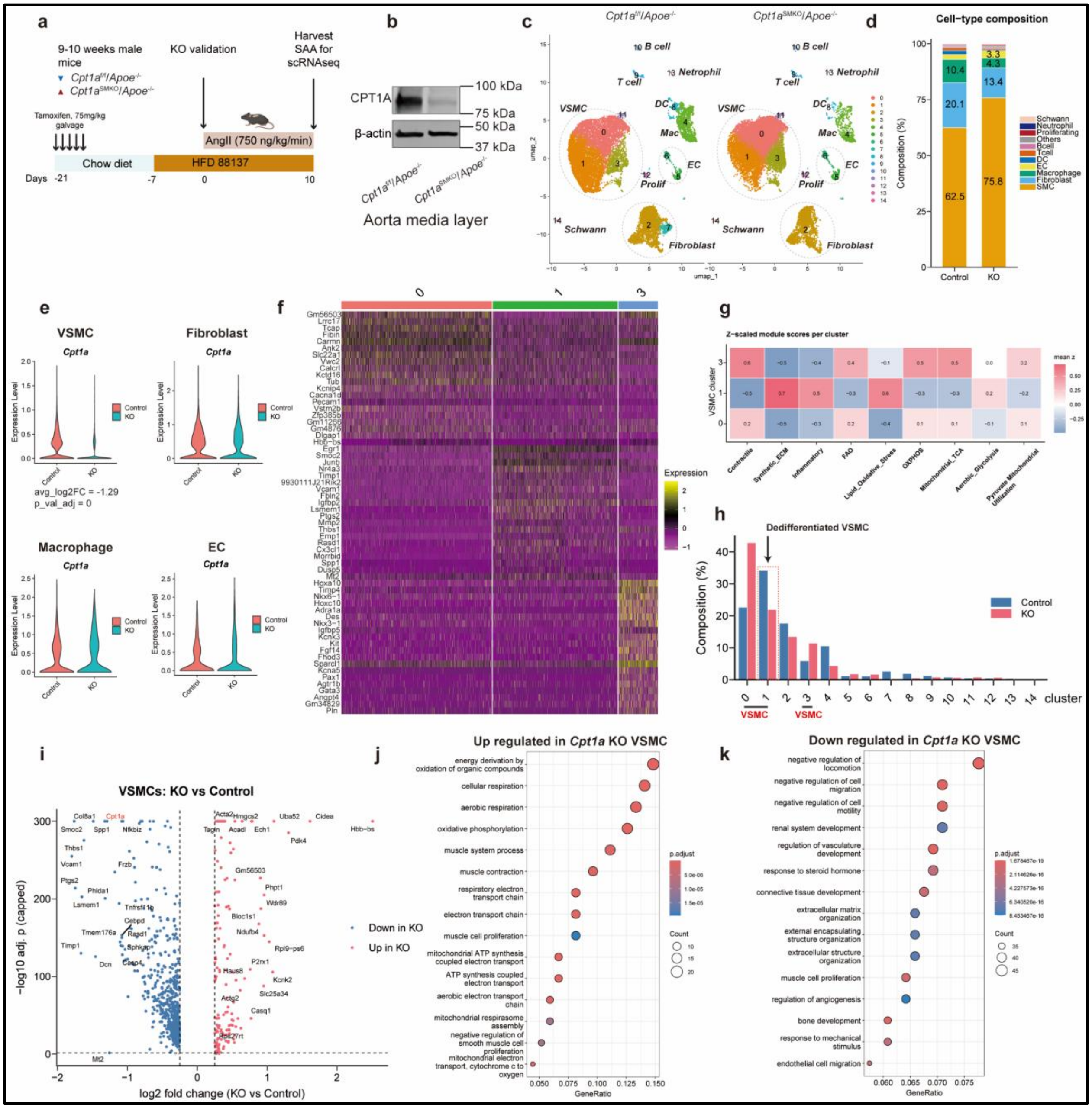


**Supplementary Figure. 5: VSMC-specific *Cpt1a* deletion preserves mitochondrial metabolic programs and contractile identity during AAA development.**

**a**, Schematic illustration of the experimental design for single-cell RNA sequencing (scRNA-seq) to investigate the effects of vascular smooth muscle cell (VSMC)-specific *Cpt1a* deletion on VSMC phenotypic remodeling during AngII-induced abdominal aortic aneurysm (AAA) development in $Apoe^{-/-}$ mice. **b**, Two weeks after Tamoxifen induction, thoracic aorta media layers from $Cpt1a^{f/f}/Apoe^{-/-}$ (control) and $Cpt1a^{SMKO}/Apoe^{-/-}$ (KO) mice were isolated and total proteins were extracted for Western blot. **c**, Uniform

Manifold Approximation and Projection (UMAP) of single cells from suprarenal abdominal aortas of $Cpt1a^{\text{f/f}}/Apoe^{\text{-/-}}$ and $Cpt1a^{\text{SMKO}}/Apoe^{\text{-/-}}$ mice, colored by Seurat clusters. Cell identities were assigned based on canonical marker gene expression and Seurat marker gene identification. **d**, Stacked bar of cell-type composition. **e**, Violin plots showing *Cpt1a* expression in VSMCs, fibroblasts, endothelial cells, and macrophages between the two experimental groups. **f**, Heatmap showing the expression of representative markers across three VSMC clusters. **g**, Box plots of z-scaled module scores for each gene set across three VSMC clusters. **h**, Composition of all Seurat clusters between $Cpt1a^{\text{f/f}}/Apoe^{\text{-/-}}$ and $Cpt1a^{\text{SMKO}}/Apoe^{\text{-/-}}$ mice. **i**, Volcano plot showing differential gene expression analysis results using FindMarkers function (min.pct = 0.25, logfc.threshold = 0.25) in all VSMCs between $Cpt1a^{\text{f/f}}/Apoe^{\text{-/-}}$ and $Cpt1a^{\text{SMKO}}/Apoe^{\text{-/-}}$ mice. **j**, Gene Ontology enrichment analysis of up regulated genes in CPT1A KO VSMCs. **k**, Gene Ontology enrichment analysis of down regulated genes in CPT1A KO VSMCs. KO, knock out; EC, endothelial cell.

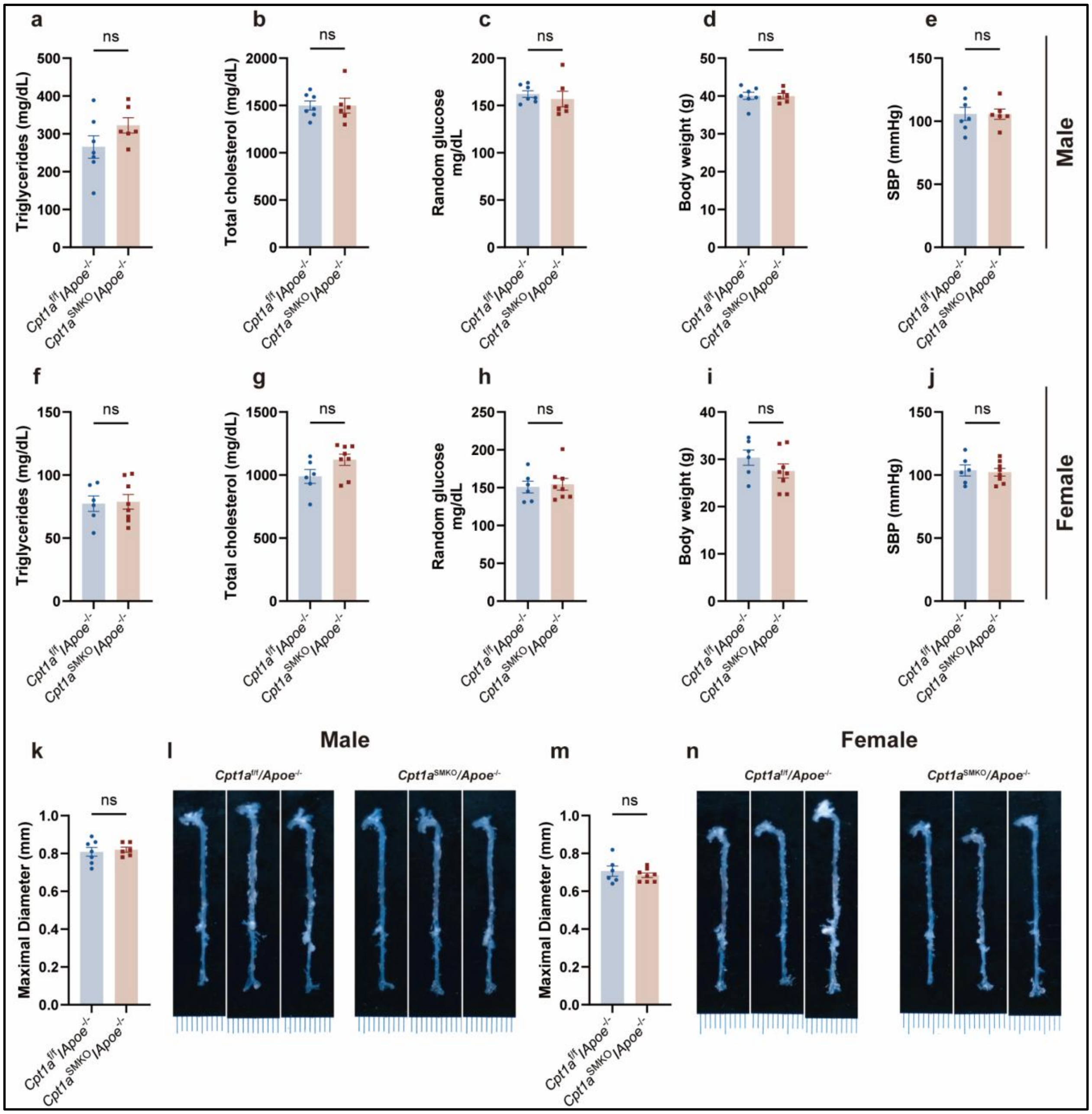


**Supplementary Figure. 6: VSMC-specific *Cpt1a* deletion does not influence abdominal aortic diameter without AngII infusion.**

Two weeks after Tamoxifen induction, $Cpt1a^{f/f}/Apoe^{-/-}$ and $Cpt1a^{SMKO}/Apoe^{-/-}$ mice were fed with high fat diet (HFD) for 5 weeks. Mice were then euthanized for measuring abdominal aorta diameter. **a-e**, Plasma triglycerides (TG, **a**), total cholesterol (TC, **b**), random glucose (**c**), body weight (**d**), and systolic blood pressure (SBP, **e**) in male

*Cpt1a*$^{f/f}$/*Apoe*$^{-/-}$ and *Cpt1a*$^{SMKO}$/*Apoe*$^{-/-}$ mice. **f-j**, Plasma TG (f), TC (**b**), random glucose (**c**), body weight (**d**), and SBP (**e**) in female *Cpt1a*$^{f/f}$/*Apoe*$^{-/-}$ and *Cpt1a*$^{SMKO}$/*Apoe*$^{-/-}$ mice. **k-n,** abdominal aortic maximal diameter (**k**, **m**) and representative aorta images (**l**, **n**) from male and female *Cpt1a*$^{f/f}$/*Apoe*$^{-/-}$ and *Cpt1a*$^{SMKO}$/*Apoe*$^{-/-}$ mice. Data are presented as dots and Mean ± SEM. Statistical analyses were conducted as follows: Unpaired t-test for **a-k**, **m**. ns, non-significant; SBP, systolic blood pressure; TG, triglycerides; TC, total cholesterol. Scale bars=1 mm (each interval) in **l** and **n**.

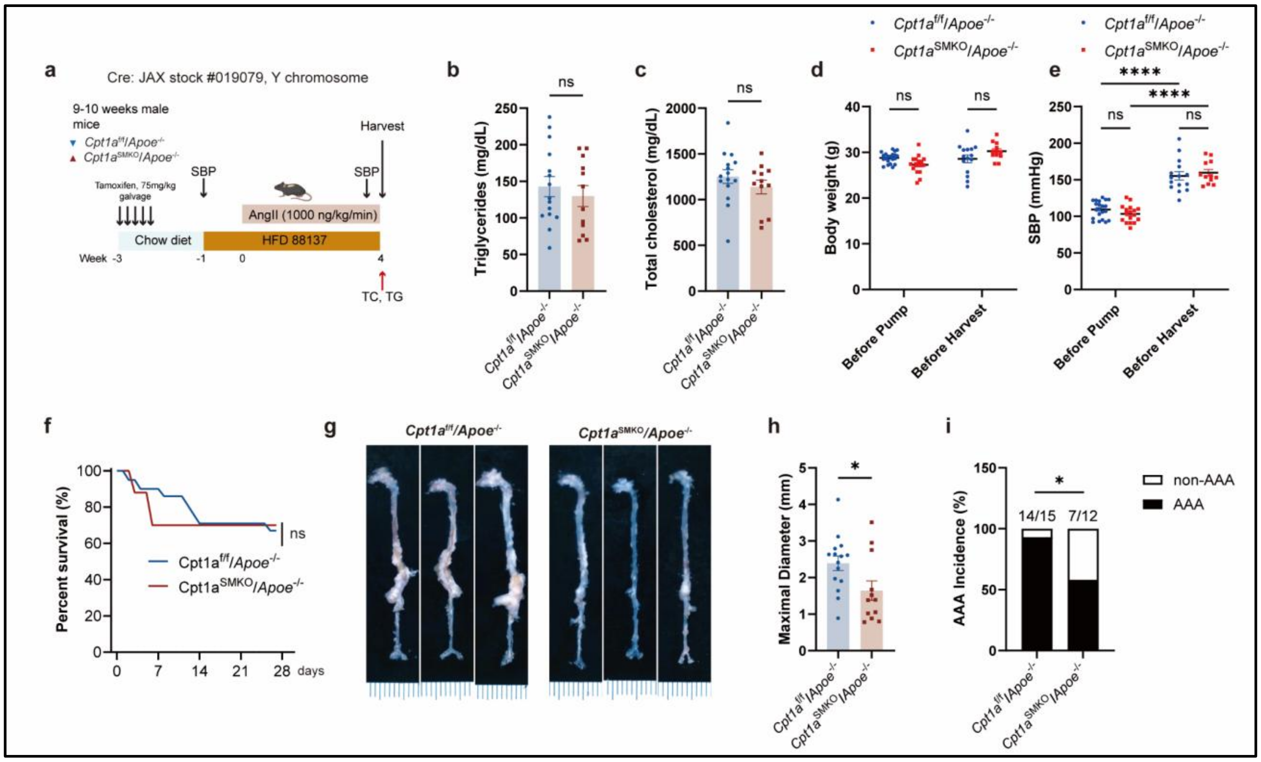


**Supplementary Figure. 7: VSMC-specific *Cpt1a* deletion protectes against AAA Development in Y chromosome-linked *Myh11*-Cre mice and floxed control.**

**a**, Schematic design to investigate the effects of vascular smooth muscle cell (VSMC)-specific *Cpt1a* deletion on AngII-induced abdominal aortic aneurysm (AAA) development in $Apoe^{-/-}$ mice. The Y chromosome-linked *Myh11*-Cre mice were crossbred with $Cpt1a^{f/f}/Apoe^{-/-}$ mice to generate $Cpt1a^{SMKO}/Apoe^{-/-}$ male mice. At the end of the study, plasma samples were collected and subjected to analytical chemistry. **b-c**, Plasma triglycerides (TG) (**b**) and total cholesterol (TC) (**c**). **d-e**, Body weight (**d**) and systolic blood pressure (SBP) (**e**) measured before AngII infusion and before tissue harvest in male mice. **f**, Survival curves of male mice during 4 weeks of AngII infusion. **g,** Representative aorta of $Cpt1a^{f/f}/Apoe^{-/-}$ and $Cpt1a^{SMKO}/Apoe^{-/-}$ male mice after 4 weeks of AngII infusion. **h**, maximal suprarenal abdominal aortic diameter. **i**, AAA incidence. Data are presented as dots and Mean ± SEM (**b-e**, **h-i**). Statistical analyses were conducted as follows: Unpaired t-test for **b**, **h**; Mann-Whitney U test for **c**, **e**; Two-way ANOVA followed by Sidak post hoc analysis for **d**; Log-rank test for **f**; Chi-Squared test for **i**. *, $P < 0.05$; ****, $P < 0.0001$; ns, non-significant; TG, triglycerides; TC, total cholesterol; SBP, systolic blood pressure. Scale bars=1 mm (each interval) in **g**.

### **Supplementary Tables (**separate Excel tables**)**

**Supplementary Table 1:** Information on human tissue samples used in the present study

**Supplementary Table 2:** Differentially expressed gene analysis of human AAA tissues from patients with and without diabetes

**Supplementary Table 3:** Differentially expressed gene analysis in the STZ-induced diabetic AAA study in mice

**Supplementary Table 4:** Differentially expressed gene analysis in the hAPOC3 Tg-induced hypertriglyceridemia AAA study in mice

**Supplementary Table 5:** Differentially expressed gene analysis in TGF-β + 2DG study (24 hours) in HASMCs

**Supplementary Table 6:** Differentially expressed gene analysis in TGF-β + palmitic acid study (24 hours) in HASMCs

**Supplementary Table 7:** Differentially expressed gene analysis in TGF-β + palmitic acid study (6 hours) in HASMCs

**Supplementary Table 8:** Differentially expressed gene analysis in CPT1A knockdown + TGF-β treatment study in HASMCs

**Supplementary Table 9:** Correlation of CPT1A protein level and all lipid levels in human aorta

**Supplementary Table 10:** Marker genes of the three VSMC subclusters identified using the FindMarkers function in single cell RNA-seq analysis

**Supplementary Table 11:** Differentially expressed genes in VSMCs between VSMC-specific *Cpt1a* knockout and control mice in single-cell RNA-seq analysis

**Supplementary Table 12:** Primer list for real-time PCR

**Supplementary Table 13:** Marker genes of all cell clusters identified by Seurat in single cell RNA-seq analysis
